# Reconstructing Millimeter-Resolved Cortical and Subcortical Neural Cascades from Simultaneous EEG-fMRI via Scale-Matched Latent Fusion

**DOI:** 10.64898/2026.12.03.771202

**Authors:** Jordan Muraskin

## Abstract

Imaging the rapid spatiotemporal brain dynamics of human perceptual decision-making remains challenging because no single non-invasive modality combines millimeter spatial precision with millisecond temporal resolution. Simultaneous electroencephalography and functional magnetic resonance imaging (EEG-fMRI) bridges these scales by measuring electrical potentials and hemodynamic responses across the same trials, yet existing fusion methods restrict analysis to predefined event-related potential (ERP) windows, compress multi-channel EEG into single scalar discriminators, or rely on deep neural networks requiring coarse spatiotemporal downsampling. Here, we present a closed-form, unsupervised within-subject bidirectional transcoding framework linking single-trial multi-channel EEG and 3 mm whole-brain fMRI through a data-driven group spatial dictionary (*K* = 48 continuous atoms across *V* = 60,676 gray matter voxels). To prevent circularity, a stratified calibration subset of 60 trials per subject (1,020 trials cohort-wide) is held out exclusively for sparse dictionary learning and excluded from downstream evaluation. On the remaining 11,455 experimental trials across *N* = 17 participants (OpenNeuro DS000116 auditory and visual oddball tasks), single-trial BOLD volumes and 34-channel EEG epochs are linked within each subject via exact Sherman-Morrison Leave-One-Out (LOO) ridge regression, combined using variance-matched equal fusion (*ω* = 0.50), and mapped back to scalp EEG via a point-by-point local forward model smoothed with a ±25 ms 3-tap finite impulse response filter. Within-subject LOO forward reconstructions recovered empirical scalp ERPs with subject-average correlations of *r* = 0.8482 ± 0.0268 at Pz (grand-average *r* = 0.9620, 0 ms peak latency error) and *r* = 0.8168 ± 0.0248 at Fz (all-channel 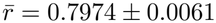 forward scalp AUC = 0.7901 ± 0.0729), while reverse EEG transcoding significantly reconstructed single-trial whole-brain BOLD maps across 99.0% of gray matter (60,062 voxels, *p*_FWE_ *<* 0.05; joint latent AUC = 0.8660 ± 0.0509). Minimum-norm Tikhonov backprojection and group 4D spatiotemporal TFCE (+100 to + 700 ms, 10,000 permutations) resolved continuous ERP- and lateralized readiness potential (LRP)-like cascades across the thalamus (+225–250 ms relay), dorsal anterior cingulate cortex (biphasic +225 ms and +400–425 ms), anterior insula (+425–450 ms), contralateral primary motor cortex (peaking at +425 ms alongside mean reaction time 400.7 ms), and task-suppressed default mode hubs (+425 ms), providing a fast, deterministic alternative to supervised or deep multimodal fusion.

## 1 Introduction

The spatiotemporal brain dynamics that underlie even simple human decisions are difficult to measure non-invasively. Standard blood-oxygen-level-dependent (BOLD) functional magnetic resonance imaging (fMRI) provides millimeter-scale spatial resolution across cortical and subcortical structures (Logothetis et al., 2001; Logothetis, 2008), yet the sluggishness of the hemodynamic response collapses rapid neural processing across an entire trial into a static map of regression weights (*β*-estimates). Conversely, scalp electroencephalography (EEG) captures electrophysiological activity with millisecond temporal precision, allowing classic event-related potentials (ERPs) and motor preparation signals such as the lateralized readiness potential (LRP) to be tracked in real time (Coles, 1989; Gold and Shadlen, 2007; Heekeren et al., 2008). However, because scalp potentials reflect the superimposed activity of distributed cortical generators blurred by volume conduction through the skull and cerebrospinal fluid, localizing these fast time courses to specific cortical and subcortical structures remains an ill-posed inverse problem (Parra et al., 2005; Haufe et al., 2014).

Recording EEG and fMRI simultaneously during cognitive tasks offers a direct way to combine the temporal precision of electrophysiology with the spatial resolution of hemodynamics by leveraging trial-to-trial variability shared across both modalities (Debener et al., 2006; Sajda et al., 2009; Huster et al., 2012). Over the past two decades, a variety of analytical strategies have been developed to fuse these measurements, each providing important insights while carrying specific methodological limitations. Symmetric data-driven decompositions, such as joint or parallel Independent Component Analysis (ICA) (Calhoun et al., 2006b,a; Calhoun and Adali, 2009; Calhoun et al., 2009; Eichele et al., 2008), link trial-averaged ERPs to spatial fMRI activation maps through a shared mixing matrix across subjects. While effective for identifying macro-scale network covariation across participants, joint ICA often operates on trial-averaged waveforms and assigns a single temporal profile to an entire spatial component, preventing voxel-by-voxel estimation of distinct local latencies. Representational Similarity Analysis (RSA) offers another fusion strategy by matching pairwise stimulus dissimilarity matrices between M/EEG time windows and fMRI searchlight volumes (Kriegeskorte et al., 2008; Cichy et al., 2014, 2016). Although RSA identifies when and where categorical stimulus representations converge across modalities, it operates strictly on second-order distance matrices rather than physical neural signals, and therefore cannot reconstruct signed, ERP-like activation waveforms in individual brain regions.

To exploit single-trial variability more directly, ERP-informed General Linear Models (GLMs) extract single-trial EEG amplitudes from predefined latency windows—such as the sensory N1, N170, or decision-related P300 (Polich, 2007)—convolve them with a canonical hemodynamic response function (HRF), and enter them as parametric modulators of the BOLD signal (Debener et al., 2005; Eichele et al., 2005; Philiastides and Sajda, 2006, 2007; Philiastides et al., 2021). Extending this concept across the peristimulus timeline, sliding-window regression approaches train linear classifiers on multi-channel EEG across consecutive time windows to track how trial-by-trial discriminant variability covaries with the BOLD response at each latency (Walz et al., 2013, 2014, 2015). While sliding-window GLMs avoid picking a single latency window in advance, running separate regressions at each time point does not account for the temporal autocorrelation across overlapping EEG windows. To resolve this collinearity within a single unified encoding model, Muraskin et al. (2018) deconvolved single-trial fMRI beta volumes and fit a continuous spatiotemporal forward model across all sliding-window EEG discriminant components simultaneously using Singular Value Decomposition (SVD) regularization. Although that approach demonstrated that decision-related neural cascades could be imaged across the brain, it still faced three practical constraints. First, collapsing multi-channel EEG at each time window into a single scalar discriminant score 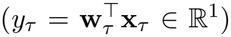 created a one-dimensional bottleneck at every latency, forcing concurrent sensory, salience, and motor processes at time *τ* to share a single trial-by-trial predictor. Second, fitting independent regressions at every voxel required aggressive SVD variance truncation (retaining 75% of feature variance); because high-amplitude late cognitive potentials such as the P300 (300–600 ms) dominate EEG variance, variance-based SVD truncation discards low-amplitude early sensory responses into the null space. Third, estimating the EEG discriminators required binary task labels (‘Target’ vs. ‘Standard’) during model training.

More recently, deep neural network architectures have been proposed to learn direct nonlinear mappings between simultaneous EEG and fMRI without relying on predefined ERP components or linear discriminators. In particular, Liu et al. (2022) developed a bidirectional convolutional neural network that translates between multi-channel EEG and whole-brain fMRI using a cyclic reconstruction loss inspired by CycleGAN (Zhu et al., 2017). While this demonstrated the feasibility of unsupervised cross-modal transcoding, training millions of convolutional parameters with stochastic gradient descent on noisy single-trial neuroimaging data is non-convex and sensitive to initialization. More importantly, to make 3D volumetric convolutions computationally tractable on single-trial data, the fMRI volumes had to be downsampled to a coarse 12 mm spatial grid and the EEG time series downsampled to 2.7 Hz (370 ms bins), sacrificing both millimeter anatomical specificity and millisecond ERP chronometry.

Consequently, there remains a clear methodological opening in multimodal neuroimaging: the ability to non-invasively reconstruct continuous, signed, ERP- and LRP-like time courses at millisecond resolution with true millimeter spatial precision (3 mm isotropic voxels) across both cortical and subcortical structures. Achieving this goal requires a model that preserves the full multi-channel spatial topography of the EEG at every time window, links single-trial EEG and fMRI within each subject without downsampling or variance-truncation bias, and produces out-of-sample predictions in physical microvolt (*µ*V) and BOLD units that can be rigorously tested across subjects.

Here, we develop and validate a closed-form, within-subject bidirectional transcoding framework that addresses these limitations using convex linear algebra. Rather than fitting uncoupled regressions at every noisy voxel, downsampling the brain to a coarse grid, or relying on fixed anatomical atlas parcellations, we first learn a data-driven group spatial subspace of *K* = 48 continuous whole-brain spatial atoms (**S**_group_ ∈ R^48×60,676^) via sparse dictionary learning on a stratified calibration subset of 60 trials per subject (12 targets and 48 standards, matching the 20%*/*80% task ratio), which are then left out of the subsequent evaluation analyses. Within each subject’s remaining trials, we project 3 mm single-trial BOLD volumes (*V* = 60,676 gray matter voxels) onto the learned spatial dictionary and map multi-channel single-trial EEG epochs to these 48 latent states via regularized ridge regression. We then fuse the subject’s fMRI- and EEG-derived latent representations using a variance-matched equal fusion rule that places both modalities on an equal footing regardless of their raw measurement units. To map these fused latent states to continuous scalp potentials without temporal smearing from late high-amplitude components into the pre-stimulus baseline, we estimate a point-by-point local forward model at each latency regularized with a compact 3-tap finite impulse response (FIR) filter (±25 ms). Finally, we invert each subject’s local forward lead fields via minimum-norm Tikhonov regularization to project target-minus-standard scalp difference waves directly back into all 60,676 gray matter voxels for each subject, and combine the resulting 4D spatiotemporal maps across subjects (*N* = 17) for group-level family-wise error inference via 4D Threshold-Free Cluster Enhancement (TFCE). Applying this within-subject LOO framework to simultaneous EEG-fMRI recordings during auditory and visual oddball decision-making (Walz et al., 2013, 2018; Markiewicz et al., 2021), we show that the model accurately reconstructs held-out scalp

ERPs and single-trial BOLD response maps, while resolving the millisecond-by-millisecond neural cascade across the thalamus, anterior insula, dorsal anterior cingulate cortex (dACC), primary motor cortex (peaking right at the mean behavioral reaction time), and task-suppressed default mode network (DMN).

## 2 Materials and Methods

### 2.1 Simultaneous EEG-fMRI Dataset and Preprocessing

We analyzed simultaneous 3T EEG-fMRI recordings from the publicly available, fully de-identified OpenNeuro DS000116 dataset (Walz et al., 2013, 2018; Markiewicz et al., 2021). Original data collection was approved by the Columbia University Institutional Review Board with written informed consent obtained from all participants (Walz et al., 2013), and no new human participant data were collected for the present secondary analysis. Seventeen healthy participants (*N* = 17; 6 females, mean age 27.7 years, range 20–40 years) performed separate blocks of auditory and visual oddball target detection runs inside a 3T Philips Achieva MRI scanner. Across both sensory modalities, participants completed 3 auditory runs and 3 visual runs (125 total stimuli per run), yielding approximately 711–748 valid artifact-free single trials per subject (12,475 total recorded trials across the 17 subjects). From each subject, 60 stratified single trials (12 target, 48 standard; 1,020 trials cohort-wide) were held out strictly for spatial dictionary learning, leaving *P*_*i*_ ∈ [651, 688] clean experimental trials per participant 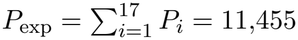 experimental trials cohort-wide) for all downstream within-subject cross-validation and statistical evaluations.

In each run, 80% of stimuli were standard cues (390 Hz pure tone in auditory runs; small green circle in visual runs) requiring no motor response, and 20% were target oddball stimuli (broadband “laser gun” sound in auditory runs; large red circle in visual runs) requiring an immediate right-hand index finger button press. As reported in Walz et al. (2013), participants responded to target stimuli with high accuracy (98.3 ± 2.0% for auditory runs; 98.4 ± 1.7% for visual runs) and mean behavioral reaction times (RT) of 404.1 ± 58.3 ms for auditory targets and 397.2 ± 38.9 ms for visual targets (combined mean target RT = 400.7 ms).

Simultaneous EEG was continuously recorded at 1,000 Hz using a custom MR-compatible 43-lead bipolar cap with an isolated common reference (Goldman et al., 2000, 2009; Walz et al., 2013), yielding *C* = 34 standard monopolar scalp channels aligned to the international 10–20 montage after bipolar-to-monopolar conversion. Gradient switching and ballistocardiogram (BCG) artifacts were removed using template subtraction and Independent Component Analysis (ICA), followed by zero-phase band-pass filtering between 0.5 Hz and 50 Hz. To match our prior sliding-window spatiotemporal analyses (Walz et al., 2013; Muraskin et al., 2018), single-trial EEG signals were baseline-corrected (−100 to 0 ms) and extracted across *T* = 37 overlapping 50 ms boxcar windows shifted in 25 ms increments from −100 ms to +800 ms relative to stimulus onset (*τ*_1_ = −100 ms, *τ*_2_ = −75 ms, …, *τ*_37_ = +800 ms). For each subject *i* ∈ {1, …, 17}, this produced a single-trial EEG data tensor 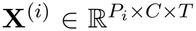 (with *C* = 34 channels and *T* = 37 time windows) in physical microvolt (*µ*V) units.

Whole-brain Echo-Planar Imaging (EPI) fMRI volumes were acquired concurrently (*TR* = 2.0 s, *TE* = 35 ms, 32 axial slices, 3 × 3 × 4 mm acquisition resolution) and preprocessed using `FSL` (v6.0.7.23; Jenkinson et al. 2012). Each participant’s high-resolution T1-weighted structural MRI underwent brain extraction with `BET` (fractional intensity threshold 0.4, robust center estimation; Smith 2002), bias-field correction and tissue segmentation with `FAST` (Zhang et al., 2001) (thresholding the white-matter partial-volume map at 0.5), and spatial normalization to the 2 mm MNI152 template via 12-DOF affine registration (`FLIRT`, correlation-ratio cost; Jenkinson et al. 2002) followed by nonlinear warping (`FNIRT`). Functional EPI runs underwent slice-timing correction using the dataset’s acquisition slice order (`slicetimer`), rigid-body head motion correction to the middle volume of each run (`MCFLIRT`; Jenkinson et al. 2002), and temporal high-pass filtering (100 s cutoff via `fslmaths -bptf 25.0 -1` with run mean restoration). Each run’s middle volume was coregistered to the participant’s T1-weighted image using boundary-based registration (`epi_reg` BBR; Greve and Fischl 2009) with the `FAST` white-matter mask, and the combined EPI-to-T1 affine and T1-to-MNI152 nonlinear warp were applied in a single trilinear interpolation step (`applywarp`) to resample each run into standard 3 mm isotropic MNI152 space (61 × 73 × 61 bounding box, *V* = 60,676 gray matter voxels defined by the group gray matter mask). Residual motion artifacts were then removed from the unsmoothed MNI-aligned BOLD time series using non-aggressive `ICA-AROMA` (Pruim et al., 2015), followed by isotropic 6 mm FWHM Gaussian spatial smoothing in `Nilearn` (Abraham et al., 2014). To obtain trial-by-trial hemodynamic response estimates despite the rapid 2–3 s jittered inter-stimulus intervals, single-trial BOLD response amplitudes (*β*-weights) were deconvolved for each run using GLMsingle (`fracridge`; Rokem and Kay 2020; Prince et al. 2022), which selects an optimal voxel-wise ridge regularization fraction, estimates a library of canonical hemodynamic response functions, and removes data-driven physiological nuisance regressors (GLMdenoise; Kay et al. 2013). Within each run, single-trial *β*-volumes were *z*-scored per voxel across trials to remove baseline drift across scanner sessions, yielding a single-trial BOLD matrix 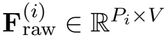 for each subject *i*. Consistent with previous multimodal conjunction analyses on this cohort (Walz et al., 2013), auditory and visual runs were combined within each participant so that the within-subject transcoding model simultaneously captures modality-specific sensory representations (encoded in auditory and visual spatial dictionary atoms activated on their respective trials) and the shared supramodal salience, decision, and right-hand motor response cascade across maximum single-subject trial counts.

### 2.2 Overview of Within-Subject Modeling and Group Inference

To relate single-trial EEG dynamics to whole-brain fMRI responses without pooling trials across participants during transcoding, all transcoding weights and out-of-sample predictions are estimated **within each individual subject** *i* ∈ {1, …, 17} using Leave-One-Out (LOO) cross-validation across that subject’s trials. Only after out-of-sample predictions, sensor-level waveforms, and voxel-space backprojections have been computed for each subject are the resulting summary maps and time courses combined across the *N* = 17 subjects for random-effects group statistical inference (*df* = 16). The framework proceeds through seven analytical stages summarized in Table 1 and illustrated schematically in Figure 1.

**Table 1:**
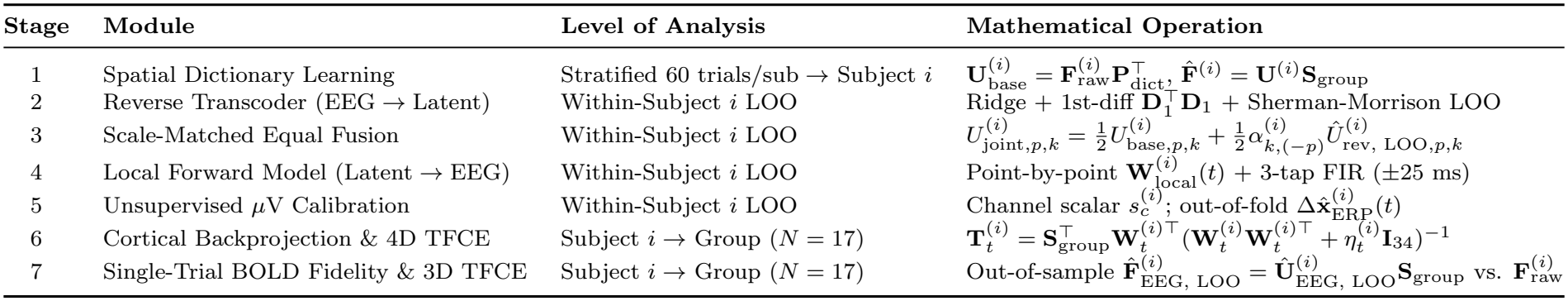
Summary of the seven analytical stages of the within-subject bidirectional EEG-fMRI transcoding and group inference framework.

| **Stage** | **Module** | **Level of Analysis** | **Mathematical Operation** |
|---|---|---|---|
| 1 | Spatial Dictionary Learning | Stratified 60 trials/sub → Subject *i* | **U**<sub>base</sub><sup>(*i*)</sup> = **F**<sub>raw</sub><sup>(*i*)</sup>**P**<sub>dict</sub><sup>⊤</sup>, $\hat{\mathbf{F}}^{(i)} = \mathbf{U}^{(i)}\mathbf{S}_{\text{group}}$ |
| 2 | Reverse Transcoder (EEG → Latent) | Within-Subject *i* LOO | Ridge + 1st-diff **D**<sub>1</sub><sup>⊤</sup>**D**<sub>1</sub> + Sherman-Morrison LOO |
| 3 | Scale-Matched Equal Fusion | Within-Subject *i* LOO | $U_{\text{joint},p,k}^{(i)} = \frac{1}{2}U_{\text{base},p,k}^{(i)} + \frac{1}{2}\alpha_{k,(-p)}^{(i)}\hat{U}_{\text{rev, LOO},p,k}^{(i)}$ |
| 4 | Local Forward Model (Latent → EEG) | Within-Subject *i* LOO | Point-by-point **W**<sub>local</sub><sup>(*i*)</sup>(*t*) + 3-tap FIR (±25 ms) |
| 5 | Unsupervised *μ*V Calibration | Within-Subject *i* LOO | Channel scalar *s*<sub>*c*</sub><sup>(*i*)</sup>; out-of-fold $\Delta\hat{\mathbf{x}}_{\text{ERP}}^{(i)}(t)$ |
| 6 | Cortical Backprojection & 4D TFCE | Subject *i* → Group (*N* = 17) | **T**<sub>*t*</sub><sup>(*i*)</sup> = **S**<sub>group</sub><sup>⊤</sup>**W**<sub>*t*</sub><sup>(*i*)⊤</sup>(**W**<sub>*t*</sub><sup>(*i*)</sup>**W**<sub>*t*</sub><sup>(*i*)⊤</sup> + *η*<sub>*t*</sub><sup>(*i*)</sup>**I**<sub>34</sub>)<sup>−1</sup> |
| 7 | Single-Trial BOLD Fidelity & 3D TFCE | Subject *i* → Group (*N* = 17) | Out-of-sample $\hat{\mathbf{F}}_{\text{EEG, LOO}}^{(i)} = \hat{\mathbf{U}}_{\text{EEG, LOO}}^{(i)}\mathbf{S}_{\text{group}}$ vs. **F**<sub>raw</sub><sup>(*i*)</sup> |

**Figure 1:**
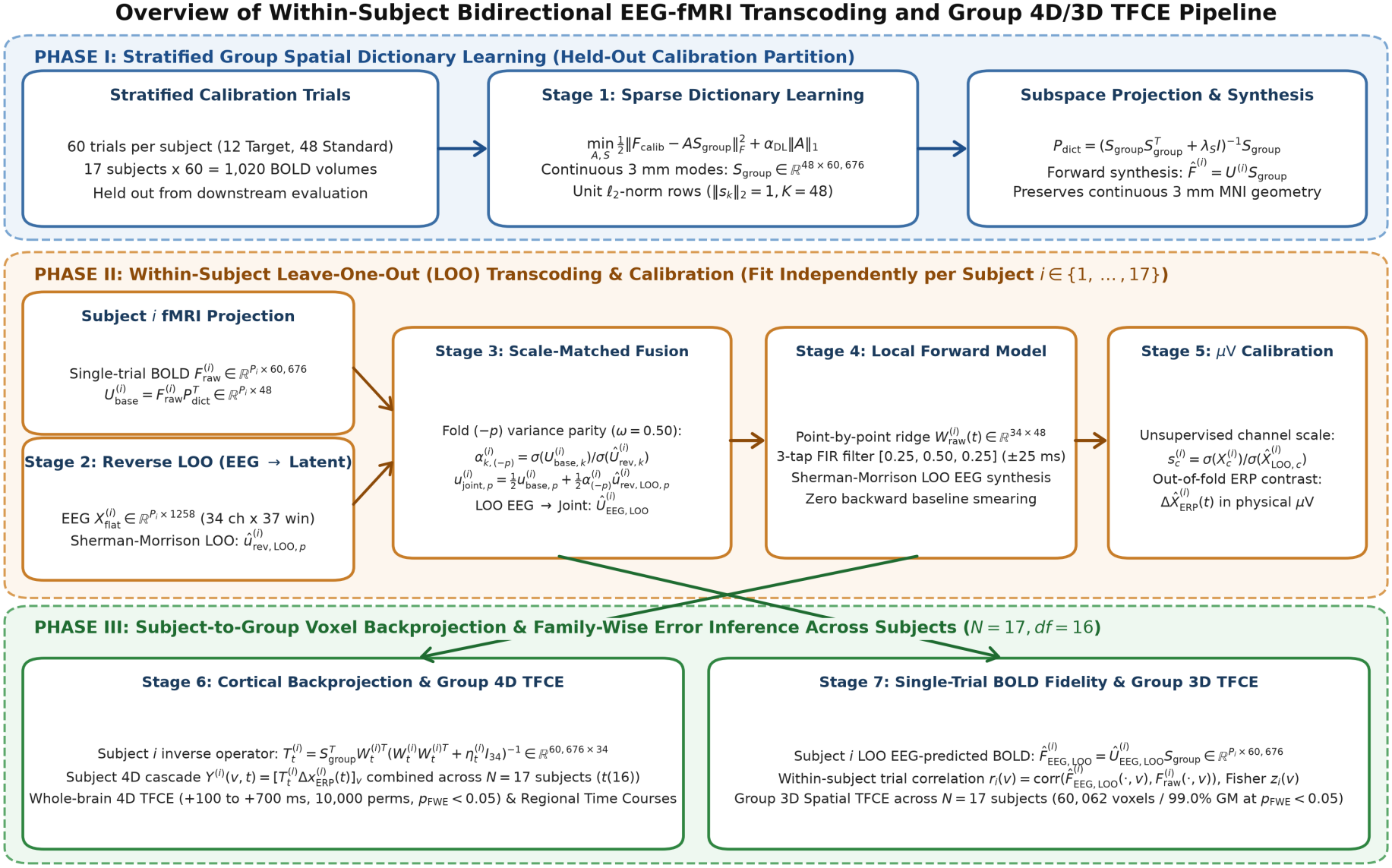
Schematic overview of the three-phase within-subject bidirectional EEG-fMRI transcoding and group inference architecture. **Phase I (top):** A stratified calibration subset of 60 trials per subject (12 targets and 48 standards; 1,020 volumes total) is held out to train the *K* = 48 continuous 3 mm group spatial dictionary (**S**_group_ ∈ R^48×60,676^) via sparse dictionary learning and excluded from subsequent testing. **Phase II (middle):** Within each individual subject *i* ∈ {1, …, 17}, single-trial BOLD volumes and multi-channel EEG epochs are linked via Sherman-Morrison Leave-One-Out (LOO) reverse ridge regression (Stage 2), variance-matched equal fusion (*ω* = 0.50, Stage 3), point-by-point local forward modeling with a 3-tap FIR filter (±25 ms, Stage 4), and unsupervised microvolt calibration (Stage 5). **Phase III (bottom):** Subject-level cortical backprojections (Stage 6) and out-of-sample EEG-reconstructed single-trial BOLD maps (Stage 7) are combined across the *N* = 17 subjects (*df* = 16) for whole-brain 4D spatiotemporal and 3D spatial TFCE inference.

### 2.3 Stage 1: Stratified Data-Driven Spatial Dictionary Learning and Subspace Projection

Fitting independent regressions at each of the *V* = 60,676 gray matter voxels on single-trial BOLD data suffers from low voxel-wise signal-to-noise ratio (SNR), whereas downsampling the brain to a coarse 12 mm grid (Liu et al., 2022) or imposing fixed anatomical atlas boundaries sacrifices continuous millimeter-level spatial topography. Instead, we learn a data-driven Group Spatial Dictionary **S**_group_ ∈ R^*K*×*V*^ (*K* = 48 spatial atoms across *V* = 60,676 voxels in 3 mm MNI space) directly from a held-out stratified calibration subset using Mini-Batch Sparse Dictionary Learning (Mairal et al., 2010) as implemented in `scikit-learn` (`MiniBatchDictionaryLearning`; Pedregosa et al. 2011).

Specifically, for each of the *N* = 17 participants, we randomly sampled a stratified calibration set of 60 single trials consisting of 12 target trials and 48 standard trials (preserving the exact 20% target / 80% standard oddball task ratio), yielding 17 × 60 = 1,020 calibration BOLD volumes **F**_calib_ ∈ R^1,020×60,676^. These 60 calibration trials per subject were used strictly to learn the group spatial subspace and were excluded from subsequent model evaluation experiments to prevent circularity or data leakage. The remaining *P*_*i*_ ∈ [651, 688] clean experimental trials per participant 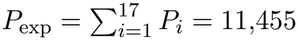experimental trials cohort-wide) constituted the independent dataset for all downstream within-subject cross-validation, transcoder fitting, and statistical evaluations. On **F**_calib_, we solved the sparse dictionary matrix factorization problem:

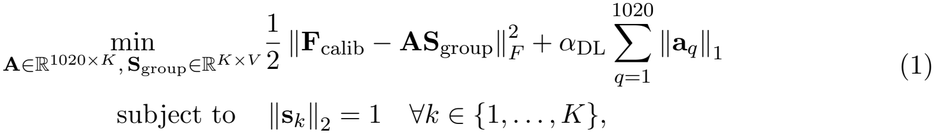

with *K* = 48 atoms and *l*_1_ sparsity penalty *α*_DL_ = 1.0 (mini-batch size 128, 30 iterations). Benchmarking dictionary dimensions *K* ∈ {32, 48, 96} against unreduced 60,676-voxel regressions showed that *K* = 48 provided the optimal bias-variance trade-off for single-subject trial counts (*P*_*i*_ ≈ 674), capturing all major sensory, subcortical, salience, motor, and default-mode networks without over-parameterizing the within-subject regressions. Because the spatial dictionary atoms **s**_*k*_ ∈ ℝ^1×60,676^ are learned continuously across all 60,676 gray matter voxels without hard parcel boundaries, they capture spatially overlapping, functionally coherent whole-brain networks with smooth 3 mm voxel-level topography.

Because the learned dictionary rows **s**_*k*_ have unit *l*_2_-norm (∥**s**_*k*_∥_2_ = 1) and small but non-zero spatial overlap across functional networks, we project each subject’s single-trial BOLD volumes 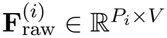onto the *K* = 48 latent coordinates via the regularized pseudoinverse projection operator **P**_dict_ ∈ ℝ^*K*×*V*^ :

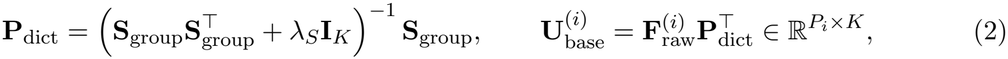

where 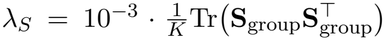 ensures well-conditioned inversion. From any latent coordinate matrix 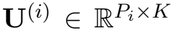(with trial rows 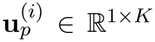), the full 60,676-voxel 3 mm whole-brain volumes are synthesized continuously via linear combination of the spatial dictionary atoms:

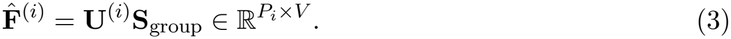

### 2.4 Stage 2: Within-Subject Reverse Transcoding (EEG to Latent Space)

For each subject *i*, the reverse transcoder learns a linear mapping from that subject’s single-trial multi-channel EEG epoch 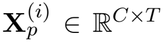 to the *K* = 48 latent spatial dictionary states 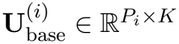. Concatenating each trial’s *C*-channel scalp potential vectors 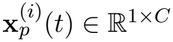 across the *T* = 37 time windows into a single row vector 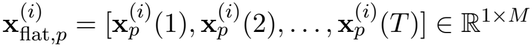 where *M* = *T* ×*C* = 37×34 = 1,258, and stacking all *P*_*i*_ trials for subject *i* yields the design matrix 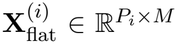. We estimate subject *i*’s reverse weight matrix 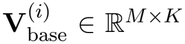 by minimizing a convex quadratic objective with both an *l*_2_ ridge penalty (Hoerl and Kennard, 1970) and a first-difference temporal smoothness penalty across adjacent 25 ms windows:

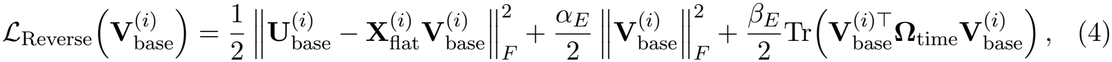

where *α*_*E*_ = 10^5^, *β*_*E*_ = 5 × 10^5^, and 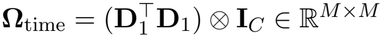penalizes rapid sample-to-sample oscillations between consecutive 25 ms windows via the first-difference operator **D**_1_ ∈ ℝ^(*T* −1)×*T*^. Setting 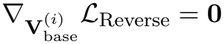 yields the exact closed-form normal equation for subject *i*:

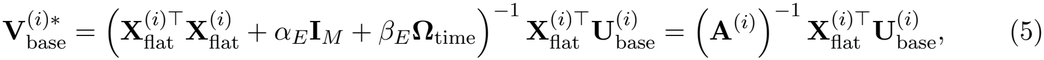

where **A**^(*i*)^ ∈ ℝ^1258×1258^ is symmetric positive-definite (**A**^(*i*)^ ≻ 0).

To evaluate out-of-sample single-trial generalization within subject *i* without refitting the 1,258 × 1,258 matrix inverse *P*_*i*_ separate times, we use the Sherman-Morrison rank-1 downdating (PRESS) identity (Sherman and Morrison, 1950; Allen, 1974). When trial *p* ∈ {1, …, *P*_*i*_} of subject *i* is held out, the training-fold precision matrix 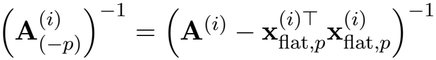 has the exact closed-form update:

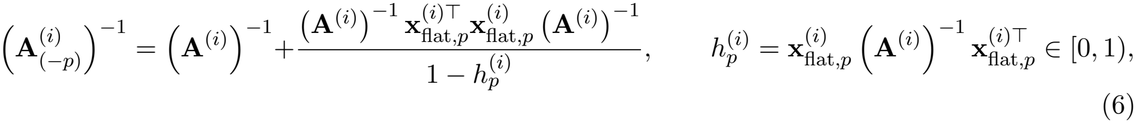

where 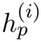 is the hat-matrix leverage of trial *p* within subject *i*. Multiplying through by the held-out feature vector 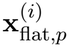 yields the exact Leave-One-Out (LOO) predicted latent state for trial *p* of subject *i*:

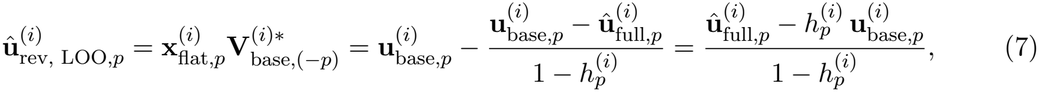

where 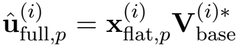. Stacking all *P*_*i*_ held-out row predictions forms 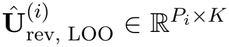 (computed across all 17 subjects in 2.58 minutes of CPU time).

### 2.5 Stage 3: Within-Subject Multimodal Latent Fusion

Within each subject *i*, we obtain two estimates of the *K* = 48 single-trial latent network states: the direct fMRI projection 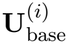 (in *z*-scored GLMsingle *β* units) and the LOO EEG-predicted projection 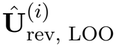,LOO(derived from regularized microvolt predictors). Because ridge shrinkage in Eq. (5) reduces the variance of 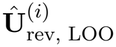 relative to 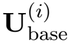, a naive unweighted average would allow the larger-variance fMRI representation to dominate the shared latent space.

To ensure that both modalities contribute equally to each subject’s joint latent representation on every LOO fold (−*p*), we match the variance of each EEG-predicted latent atom *k* ∈ {1, …, 48} to the variance of the corresponding fMRI latent atom on the *P*_*i*_ − 1 training trials (*q*≠ *p*) of subject *i*, and combine them with equal weight (*ω* = 0.50):

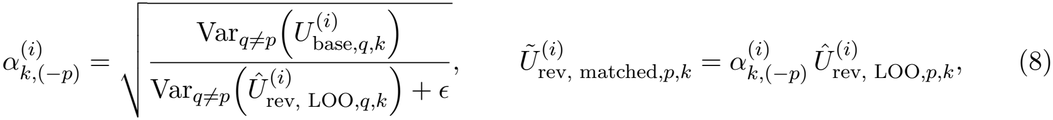

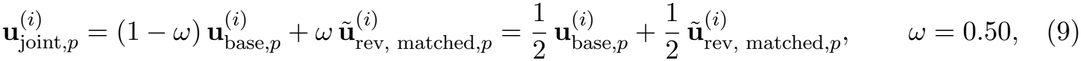

where *ϵ* = 10^−12^. Because 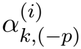 is estimated strictly on the *P*_*i*_ − 1 training trials *q* ≠ *p* of subject *i*, there is zero variance leakage from the held-out trial *p*. Finally, applying the exact LOO reverse update (Eq. 7) to predict the fused latent matrix 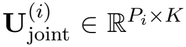 from held-out EEG alone yields the out-of-sample EEG-to-joint latent predictions 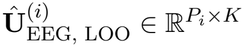 :

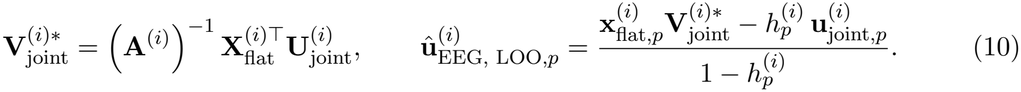

### 2.6 Stage 4: Within-Subject Point-by-Point Local Forward Modeling

To map the *K* = 48 fused latent network states 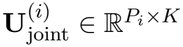 back to the *C* = 34 scalp EEG channels across the *T* = 37 peristimulus time windows within each subject *i*, we estimate a point-by-point local forward lead-field matrix 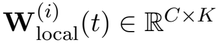 at each latency *t* ∈ {1, …, *T*}. Specifically, within subject *i*, we solve an independent ridge regression at each time window *t*:

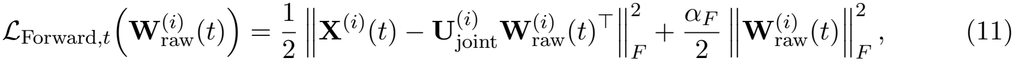

where 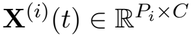 is the scalp EEG across all *C* = 34 channels at time window *t* for subject *i*, and *α*_*F*_ = 10^3^. Setting the gradient with respect to 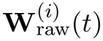 to zero gives the closed-form solution at latency *t*:

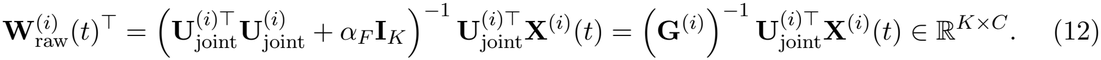

Because the 48 × 48 regularized latent Gram matrix 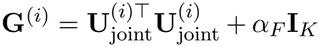 does not depend on *t*, its inverse (**G**^(*i*)^)^−1^ is computed once per subject, and the exact out-of-sample LOO forward prediction for held-out trial *p* ∈ {1, …, *P*_*i*_} of subject *i* is obtained via Sherman-Morrison rank-1 downdating with latent leverage 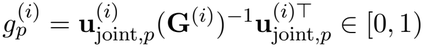 :

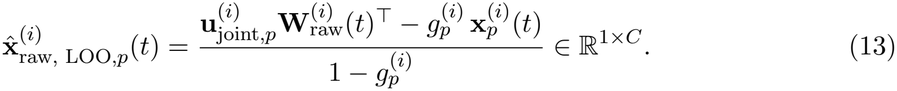

To suppress high-frequency window-to-window estimation noise while preserving local temporal boundaries (so that post-stimulus responses cannot diffuse backward into the pre-stimulus baseline), we apply a symmetric 3-tap finite impulse response (FIR) smoothing filter across adjacent 25 ms windows on both the lead fields 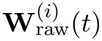 and the LOO synthesized trial time courses 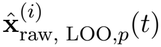

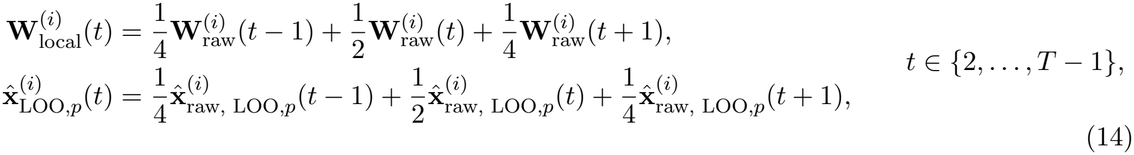

with edge-replicated boundary conditions at *t* = 1 (−100 ms) and *t* = *T* (+800 ms). Because this 3-tap binomial kernel [0.25, 0.50, 0.25] has a support of ±1 time step (±25 ms), activity at latency *t* is coupled only to its immediate neighbors *t* ± 25 ms, ensuring that post-stimulus neural activity after +50 ms has zero mathematical coupling to the pre-stimulus baseline (*t* ≤ 0 ms).

### 2.7 Stage 5: Unsupervised Within-Subject Calibration and Out-of-Fold ERP Reconstruction

All reverse and forward weights 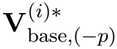 and 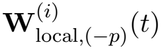 are estimated using only the continuous single-trial EEG and fMRI matrices without access to experimental task condition labels (‘Target’ vs. ‘Standard’). Because *l*_2_ ridge regularization shrinks the amplitude of forward predictions, we compute a channel-specific microvolt calibration scalar 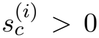 within each subject *i* so that the dispersion of the predicted EEG matches the physical microvolt dispersion of the measured EEG across trials and time windows:

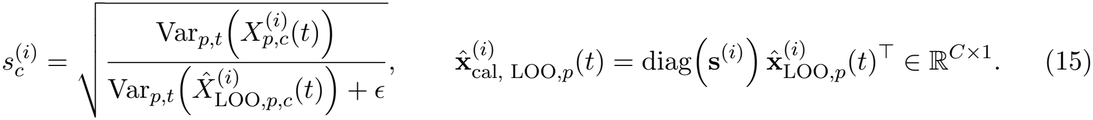

Once all *P*_*i*_ out-of-sample trial predictions have been collected for subject *i*, the subject’s reconstructed target-minus-standard ERP difference wave 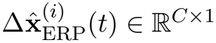is computed post-hoc by averaging the held-out predictions within each experimental condition:

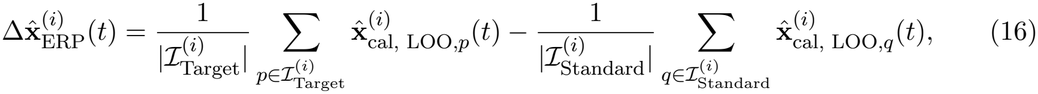

where 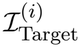 and 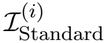 denote the indices of target and standard trials for subject *i*, and 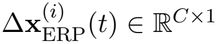 denotes the corresponding empirical target-minus-standard ERP difference wave computed from the measured EEG **X**^(*i*)^.

### 2.8 Stage 6: Cortical Backprojection and Group 4D Spatiotemporal TFCE

At each latency *t* ∈ {1, …, 37}, subject *i*’s local forward matrix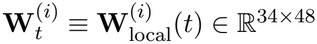 acts as an empirical lead field mapping the 48 data-driven spatial dictionary networks to the 34 scalp EEG sensors. Because mapping *C* = 34 sensors to *K* = 48 spatial atoms is underdetermined (*C < K*), we compute the minimum-norm Tikhonov pseudoinverse (Tikhonov and Arsenin, 1977) for subject *i* at each latency *t* to invert any baseline-corrected scalp EEG topography **x**^(*i*)^(*t*) ∈ R^34×1^ (whether a single trial, a condition-specific ERP, or an experimental contrast):

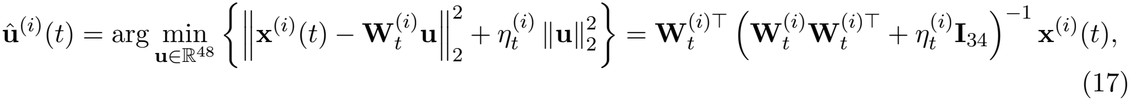

where 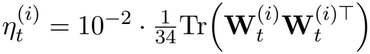 sets the regularization damping to 1% of the mean sensor-space eigenvalue energy at latency *t*. Projecting û^(*i*)^(*t*) through the spatial dictionary 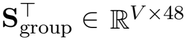 yields subject *i*’s general linear sensor-to-voxel backprojection operator 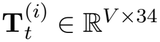:

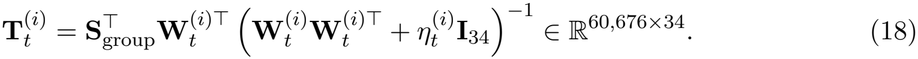

Because 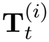 is purely linear, it can backproject individual single-trial EEG vectors 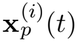, condition-specific ERPs, or experimental difference waves into 3 mm voxel space. For our group oddball contrast analysis, applying 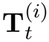 to each subject’s target-minus-standard ERP difference wave 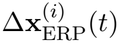 yields a continuous 4D whole-brain spatiotemporal contrast volume 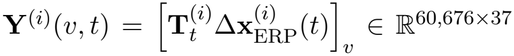 (mathematically identical to backprojecting every single trial separately and contrasting target versus standard volumes).

To combine these 4D backprojected volumes across the *N* = 17 subjects without allowing participants with higher skull conductivity or overall signal amplitude to dominate the group statistic, each subject’s 4D volume **Y**^(*i*)^(*v, t*) is normalized by its peak spatial *l*_2_-norm across time 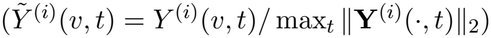. At every voxel *v* ∈ {1, …, 60,676} and latency *t*, we then compute a group-level one-sample Student’s *t*-statistic across the *N* = 17 subjects (*df* = 16):

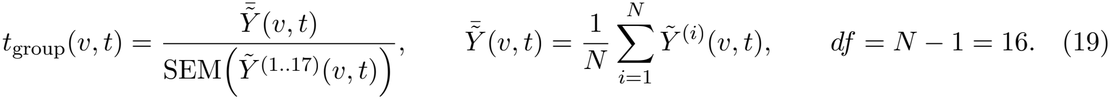

To control the family-wise error rate (*p*_FWE_ *<* 0.05) across all 60,676 voxels and time windows simultaneously without arbitrary cluster-forming thresholds, we apply 4D Spatiotemporal Threshold-Free Cluster Enhancement (4D TFCE) (Smith and Nichols, 2009) using the non-parametric permutation cluster implementation in `MNE-Python` (`mne.stats.spatio_temporal_cluster_1samp_test`; Gramfort et al. 2013), where connected components grow across the 4D spatio-temporal lattice (6-connectivity 3 mm MNI spatial adjacency constructed via `scipy.spatial.cKDTree` plus temporal adjacency at *t* ± 25 ms; Virtanen et al. 2020):

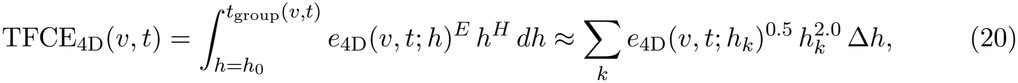

with standard parameters *E* = 0.5, *H* = 2.0, *h*_0_ = 1.0, and Δ*h* = 0.5. Null distributions of the maximum 4D TFCE statistic across the entire space-time volume are generated using 10,000 Monte Carlo sign-flip permutations across the *N* = 17 subjects, followed by a 3D 18-connectivity spatial cluster extent filter (*k* ≥ 15 voxels, `scipy.ndimage.label`; Virtanen et al. 2020). Group-level 4D inference is evaluated across the active cognitive decision window (+100 to + 700 ms, 25 windows, 25 ms steps), capturing the complete trajectory of sensory arrival, conflict monitoring, decision formation, motor response execution, and post-response evaluation.

### 2.9 Stage 7: Single-Trial Out-of-Sample BOLD Beta Reconstruction Fidelity and Group 3D Spatial TFCE

Finally, to test how accurately the reverse transcoder reconstructs single-trial fMRI activation maps from held-out EEG epochs alone, we project each subject’s out-of-sample LOO predicted latent states 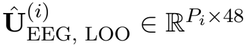 (from Eq. 10) into 3 mm voxel space via Eq. (3):

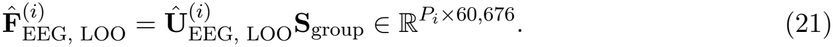

For each subject *i* ∈ {1, …, 17} and each voxel *v* ∈ {1, …, 60,676}, we compute the Pearson correlation *r*_*i*_(*v*) across subject *i*’s *P*_*i*_ single trials between the EEG-reconstructed BOLD betas 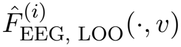and the measured GLMsingle BOLD betas 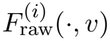, and apply the Fisher *z*-transformation:

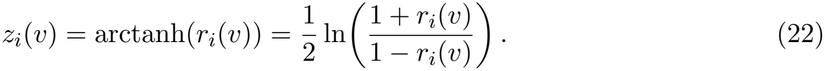

We then perform a group-level one-sample *t*-test on *z*_*i*_(*v*) across the *N* = 17 subjects (*df* = 16) at every voxel and assess whole-brain family-wise error significance (*p*_FWE_ *<* 0.05, *k* ≥ 15) using 3D spatial TFCE (*E* = 0.5, *H* = 2.0) in `MNE-Python` (Gramfort et al., 2013) across the 60,676 gray matter voxels.

### 2.10 Loss Functions

Rather than optimizing a single non-convex end-to-end neural network objective via stochastic gradient descent (Liu et al., 2022) or fitting supervised classification losses to behavioral condition labels (Muraskin et al., 2018), our framework decomposes bidirectional EEG-fMRI transcoding into four explicit, unsupervised optimization objectives: one sparse dictionary factorization solved on the held-out group calibration set (Stage 1), followed by three strictly convex quadratic objectives solved in closed form within each individual subject (Stages 2/3, 4, and 6). Table 2 summarizes what error is minimized at each stage in plain terms alongside its mathematical objective.

**Table 2:**
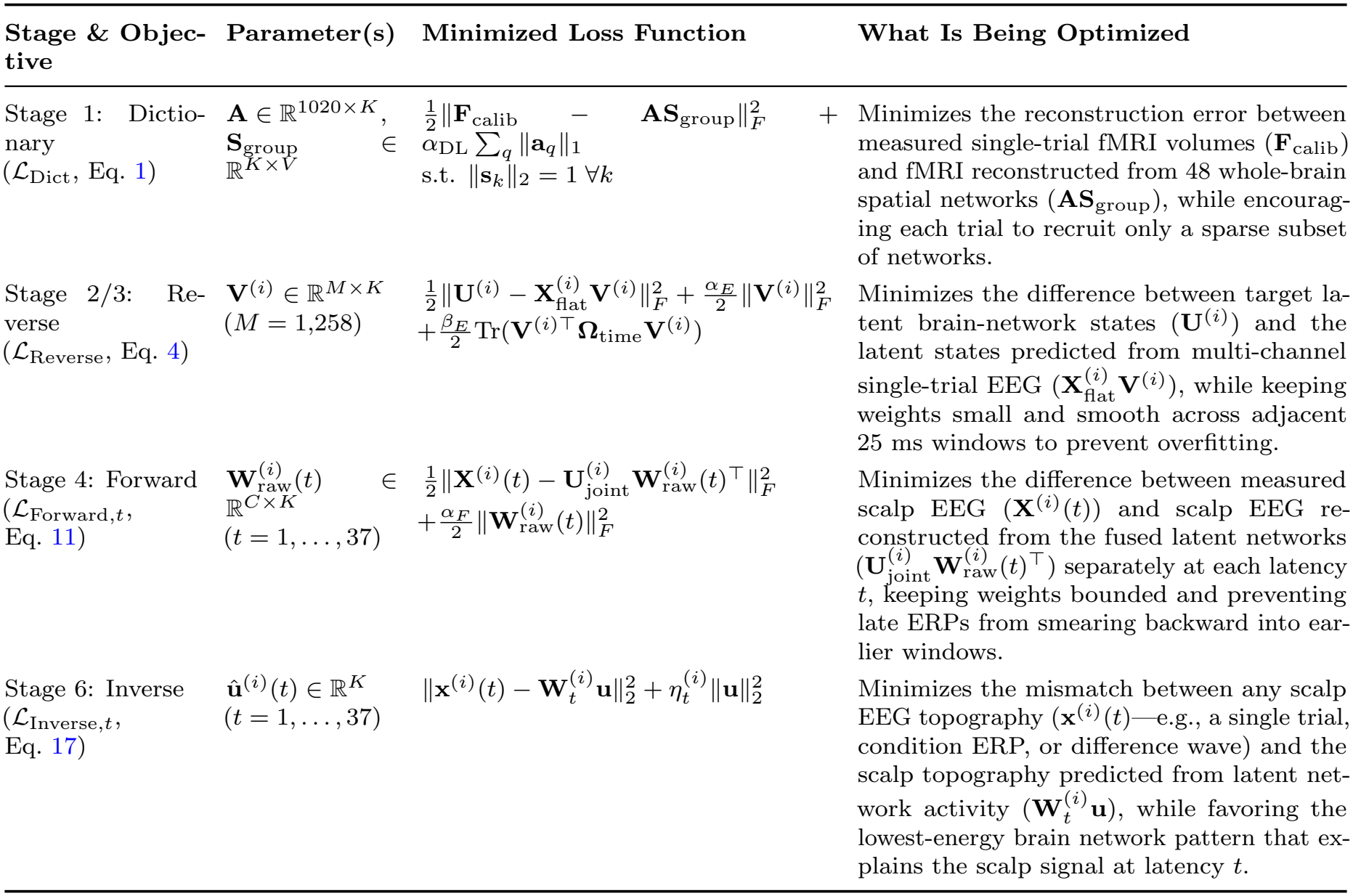
Summary of optimization objectives (loss functions) across the bidirectional EEG-fMRI transcoding pipeline.

| **Stage & Objec-tive** | **Parameter(s)** | **Minimized Loss Function** | **What Is Being Optimized** |
|---|---|---|---|
| Stage 1: Dictio-nary<br>(ℒ<sub>Dict</sub>, Eq. 1) | **A** ∈ ℝ<sup>1020×*K*</sup>, **S**<sub>group</sub> ∈ ℝ<sup>*K*×*V*</sup> | $\frac{1}{2}\Vert\mathbf{F}_{\text{calib}} - \mathbf{A}\mathbf{S}_{\text{group}}\Vert_F^2 + \alpha_{\text{DL}} \sum_q \Vert\mathbf{a}_q\Vert_1$<br>s.t. ‖**s**<sub>*k*</sub>‖<sub>2</sub> = 1 ∀*k* | Minimizes the reconstruction error between measured single-trial fMRI volumes (**F**<sub>calib</sub>) and fMRI reconstructed from 48 whole-brain spatial networks (**AS**<sub>group</sub>), while encourag-ing each trial to recruit only a sparse subset of networks. |
| Stage 2/3: Re-verse<br>(ℒ<sub>Reverse</sub>, Eq. 4) | **V**<sup>(*i*)</sup> ∈ ℝ<sup>*M*×*K*</sup><br>(*M* = 1,258) | $\frac{1}{2}\Vert\mathbf{U}^{(i)} - \mathbf{X}_{\text{flat}}^{(i)}\mathbf{V}^{(i)}\Vert_F^2 + \frac{\alpha_E}{2}\Vert\mathbf{V}^{(i)}\Vert_F^2$<br>$+\frac{\beta_E}{2}\text{Tr}(\mathbf{V}^{(i)\top}\mathbf{\Omega}_{\text{time}}\mathbf{V}^{(i)})$ | Minimizes the difference between target la-tent brain-network states (**U**<sup>(*i*)</sup>) and the latent states predicted from multi-channel single-trial EEG (**X**<sub>flat</sub><sup>(*i*)</sup>**V**<sup>(*i*)</sup>), while keeping weights small and smooth across adjacent 25 ms windows to prevent overfitting. |
| Stage 4: Forward<br>(ℒ<sub>Forward,*t*</sub>, Eq. 11) | **W**<sub>raw</sub><sup>(*i*)</sup>(*t*) ∈ ℝ<sup>*C*×*K*</sup><br>(*t* = 1, . . . , 37) | $\frac{1}{2}\Vert\mathbf{X}^{(i)}(t) - \mathbf{U}_{\text{joint}}^{(i)}\mathbf{W}_{\text{raw}}^{(i)}(t)^{\top}\Vert_F^2$<br>$+\frac{\alpha_F}{2}\Vert\mathbf{W}_{\text{raw}}^{(i)}(t)\Vert_F^2$ | Minimizes the difference between measured scalp EEG (**X**<sup>(*i*)</sup>(*t*)) and scalp EEG re-constructed from the fused latent networks (**U**<sub>joint</sub><sup>(*i*)</sup>**W**<sub>raw</sub><sup>(*i*)</sup>(*t*)<sup>⊤</sup>) separately at each latency *t*, keeping weights bounded and preventing late ERPs from smearing backward into ear-lier windows. |
| Stage 6: Inverse<br>(ℒ<sub>Inverse,*t*</sub>, Eq. 17) | **û**<sup>(*i*)</sup>(*t*) ∈ ℝ<sup>*K*</sup><br>(*t* = 1, . . . , 37) | ‖**x**<sup>(*i*)</sup>(*t*) − **W**<sub>*t*</sub><sup>(*i*)</sup>**u**‖<sub>2</sub><sup>2</sup> + *η*<sub>*t*</sub><sup>(*i*)</sup>‖**u**‖<sub>2</sub><sup>2</sup> | Minimizes the mismatch between any scalp EEG topography (**x**<sup>(*i*)</sup>(*t*)—e.g., a single trial, condition ERP, or difference wave) and the scalp topography predicted from latent net-work activity (**W**<sub>*t*</sub><sup>(*i*)</sup>**u**), while favoring the lowest-energy brain network pattern that ex-plains the scalp signal at latency *t*. |

Crucially, every within-subject transcoding loss (ℒ_Reverse_, ℒ_Forward,*t*_, and ℒ_Inverse,*t*_) has a strictly positive-definite Hessian, guaranteeing a unique global optimum without sensitivity to random initialization, learning-rate schedules, or local minima. In Stage 2, the Frobenius data-fidelity term aligns multi-channel EEG epochs to single-trial latent BOLD coordinates while the isotropic ridge term (*α*_*E*_) stabilizes the 1,258-dimensional inversion and the first-difference penalty (*β*_*E*_**Ω**_time_) enforces smooth temporal weights across consecutive 25 ms windows. In Stage 4, decoupling ℒ_Forward,*t*_ across time windows ensures that fitting the scalp lead field at latency *t* optimizes strictly local prediction error at that window alone, preventing high-amplitude late cognitive responses from corrupting early sensory or baseline estimates. The remaining intermediate operations—variance-matched equal fusion (Stage 3, Eq. 8), 3-tap binomial FIR smoothing (Stage 4, Eq. 14), and channel-wise microvolt dispersion calibration (Stage 5, Eq. 15)—are closed-form statistical normalizers rather than learned loss optimizations, preserving physical units and equal modality weighting across folds without using task labels.

### 2.11 AUC Classifications

Although experimental condition labels (‘Target’ = 1 vs. ‘Standard’ = 0) are strictly excluded from all dictionary projection, reverse transcoding, multimodal fusion, forward modeling, and microvolt calibration stages (Stages 1–5), we evaluated post-hoc single-trial classification performance via the area under the Receiver Operating Characteristic curve (ROC-AUC) to verify that the reconstructed latent, BOLD, and scalp EEG representations preserve—and enhance—behaviorally relevant neural discriminability on held-out trials.

All ROC-AUC evaluations were conducted strictly **within each individual subject** *i* ∈ {1, …, 17} across their *P*_*i*_ ∈ [651, 688] clean experimental trials (excluding the 60 calibration trials used for dictionary learning) using `scikit-learn` (Pedregosa et al., 2011). To obtain unbiased single-trial class probability estimates across each subject’s experimental trials, we used a 10-fold stratified cross-validation partition (`StratifiedKFold`, preserving the 20% target / 80% standard task ratio in every fold, fixed random seed = 42). For all low- and moderate-dimensional representations (*K* = 48 latent atoms and *C* = 34 scalp EEG electrodes), we trained a regularized Linear Discriminant Analysis (`LinearDiscriminantAnalysis`) classifier using the least-squares solver with analytical Ledoit-Wolf covariance shrinkage (Ledoit and Wolf, 2004) (`solver=‘lsqr’`, `shrinkage=‘auto’`) on each training fold (90% of trials) and generated continuous posterior target probabilities 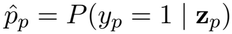 for each held-out test trial *p* (10% of trials). Out-of-fold probabilities were concatenated across all 10 folds to form a single out-of-sample probability vector 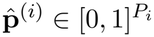, from which subject *i*’s ROC-AUC was computed directly against the binary ground-truth labels 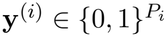 via `roc_auc_score`.

Using this identical 10-fold stratified cross-validation protocol within each participant, we evaluated five distinct single-trial representations spanning both modalities and both transcoding directions:

1. **Joint Multimodal Latent Space (AUC**_**latent**_): Regularized shrinkage LDA evaluated on each subject’s 48-dimensional out-of-sample LOO variance-matched fused latent representation 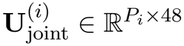 (Eq. 9).
2. **Reverse Transcoder (EEG** → **Latent, AUC**_**reverse**_): Regularized shrinkage LDA evaluated on each subject’s 48-dimensional latent states predicted exclusively from held-out single-trial EEG, assessed both on the scale-matched baseline reverse predictions 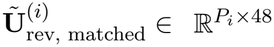 (Eq. 8) and on the out-of-sample EEG-to-joint predictions 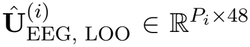 (Eq. 10).
3. **fMRI-Only Baselines (AUC**_**fMRI-latent**_ **and AUC**_**fMRI-raw**_): To benchmark multimodal latent fusion against unimodal hemodynamic decoding, we evaluated (a) the 48-dimensional fMRI-only spatial dictionary projection 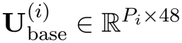 (Eq. 2) using the identical 10-fold stratified shrinkage LDA classifier, and (b) the unreduced whole-brain single-trial GLMsingle BOLD volume matrix 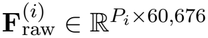 using *l*_2_-regularized logistic regression (*C* = 0.01, L-BFGS solver, evaluated via the exact dual Gram-matrix isometry of 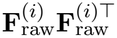 under the same 10-fold stratified splits, which is well-conditioned when *V* ≫ *P*_*i*_).
4. **Forward-Synthesized Scalp EEG (AUC**_**forward**_): Regularized shrinkage LDA evaluated across all *C* = 34 scalp electrodes of each subject’s out-of-sample calibrated forward-synthesized EEG 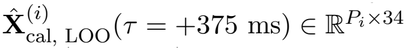 at the canonical P300 peak discrimination latency (+375 ms).
5. **Measured Scalp EEG Baseline (AUC**_**EEG**_): Regularized shrinkage LDA evaluated identically across all *C* = 34 channels of each subject’s empirical measured scalp EEG 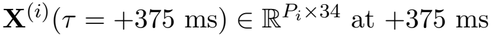.

Group-level decoding performance is summarized as the mean ± SD (and range) of within-subject ROC-AUC values across all *N* = 17 participants, and statistical differences between multimodal transcoding representations and unimodal EEG or fMRI baselines are tested via two-sided paired Student’s *t*-tests across subjects (*df* = 16).

### 2.12 Software and Implementation

Structural and functional MRI preprocessing were performed using `FSL` (v6.0.7.23; Jenkinson et al. 2012) together with `ICA-AROMA` (Pruim et al., 2015), and single-trial BOLD deconvolution was performed using `GLMsingle` (Prince et al., 2022). All transcoding, cross-validation, and statistical inference analyses were implemented in Python using `NumPy` (v2.5.3; Harris et al. 2020) and `SciPy` (v1.18.1; Virtanen et al. 2020) for closed-form linear algebra, Sherman-Morrison downdating, spatial adjacency graphs, cluster-extent filtering, and parametric group *t*-tests; `scikit-learn` (v1.9.1; Pedregosa et al. 2011) for mini-batch sparse dictionary learning, stratified cross-validation, Ledoit-Wolf shrinkage LDA, and *l*_2_-regularized logistic regression; `MNE-Python` (v1.13.2; Gramfort et al. 2013) for 4D spatiotemporal and 3D spatial TFCE permutation testing; and `Nilearn` (v0.14.1; Abraham et al. 2014) together with `NiBabel` (v5.4.2) for NIfTI volume handling, spatial smoothing, continuous 1 mm MNI152 resampling, and anatomical slice visualization. All preprocessing, transcoding, statistical inference, and figure-generation scripts are publicly available at https://github.com/jordanmuraskin/eeg-fmri-scale-matched-fusion.

## 3 Results

### 3.1 Within-Subject Leave-One-Out Cross-Validation and Scalp ERP Reconstruction Fidelity

To ensure that all reported reconstructions reflect genuine single-trial generalization within each participant rather than overfitting or cross-subject pooling, every trial *p* ∈ {1, …, *P*_*i*_} of each subject *i* ∈ {1, …, 17} (*P*_*i*_ ∈ [651, 688] clean experimental trials per subject across 6 runs) was predicted strictly out-of-sample by holding out trial *p* from subject *i*’s data, estimating all reverse, fusion, forward, and calibration parameters on subject *i*’s remaining *P*_*i*_ − 1 trials, and predicting the held-out trial. Across the 17 participants, the Sherman-Morrison rank-1 downdating formulation (Eq. 7) completed all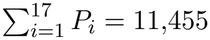 within-subject Leave-One-Out (LOO) folds in 2.58 minutes of CPU wall-clock time (~ 9.1 s per subject), providing deterministic out-of-sample predictions with zero random fold-partition variance.

When evaluating single-trial target-versus-standard discriminability within each participant via 10-fold stratified cross-validation (Section 2.11), regularized shrinkage LDA on the out-of-sample LOO fused latent space 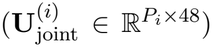 achieved a group-mean area under the ROC curve (AUC) of 0.8660 ± 0.0509 (SD across *N* = 17 subjects; range 0.7440–0.9454), while pure EEG-to-latent reverse transcoding achieved AUC = 0.8232 ± 0.0684 on the scale-matched baseline predictions (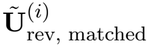, range 0.6660–0.9262) and AUC = 0.8625 ± 0.0648 on the joint-target predictions 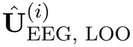, range 0.6892–0.9483). Compared against unimodal single-trial fMRI decoding—which achieved AUC = 0.6967 ± 0.0554 (SEM = 0.0138) on unreduced whole-brain GLMsingle *β*-maps 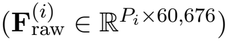 via *l*_2_-regularized logistic regression and AUC =0.6833 ± 0.0533 (SEM = 0.0133) on fMRI-only spatial dictionary projections 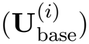—scale-matched multimodal latent fusion improved single-trial discriminability by +0.1693 AUC over raw whole-brain fMRI (*t*(16) = 8.49, *p* = 2.53 × 10^−7^, paired *t*-test across the 17 subjects) and by +0.1827 AUC over fMRI-only dictionary projections (*t*(16) = 11.83, *p* = 2.52 × 10^−9^), while pure EEG-to-latent reverse transcoding alone outperformed raw whole-brain fMRI by +0.1266 AUC (*t*(16) = 5.26, *p* = 7.72 × 10^−5^) by suppressing uncorrelated voxel-level hemodynamic measurement noise.

We next verified that the point-by-point local forward model 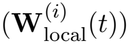 and channel calibration scalars 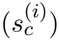 accurately recover physical scalp event-related potentials (ERPs) on held-out trials within each subject. For each participant *i* ∈ {1, …, 17}, out-of-sample predicted single-trial EEG waveforms 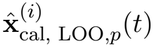 (in *µ*V, Eq. 15) were averaged separately across target and standard trials to form subject-specific reconstructed ERP difference waves 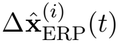) (Eq. 16), which were then compared against the true measured scalp ERP difference waves 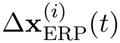 across the *N* = 17 subjects (Figure 2).

**Figure 2:**
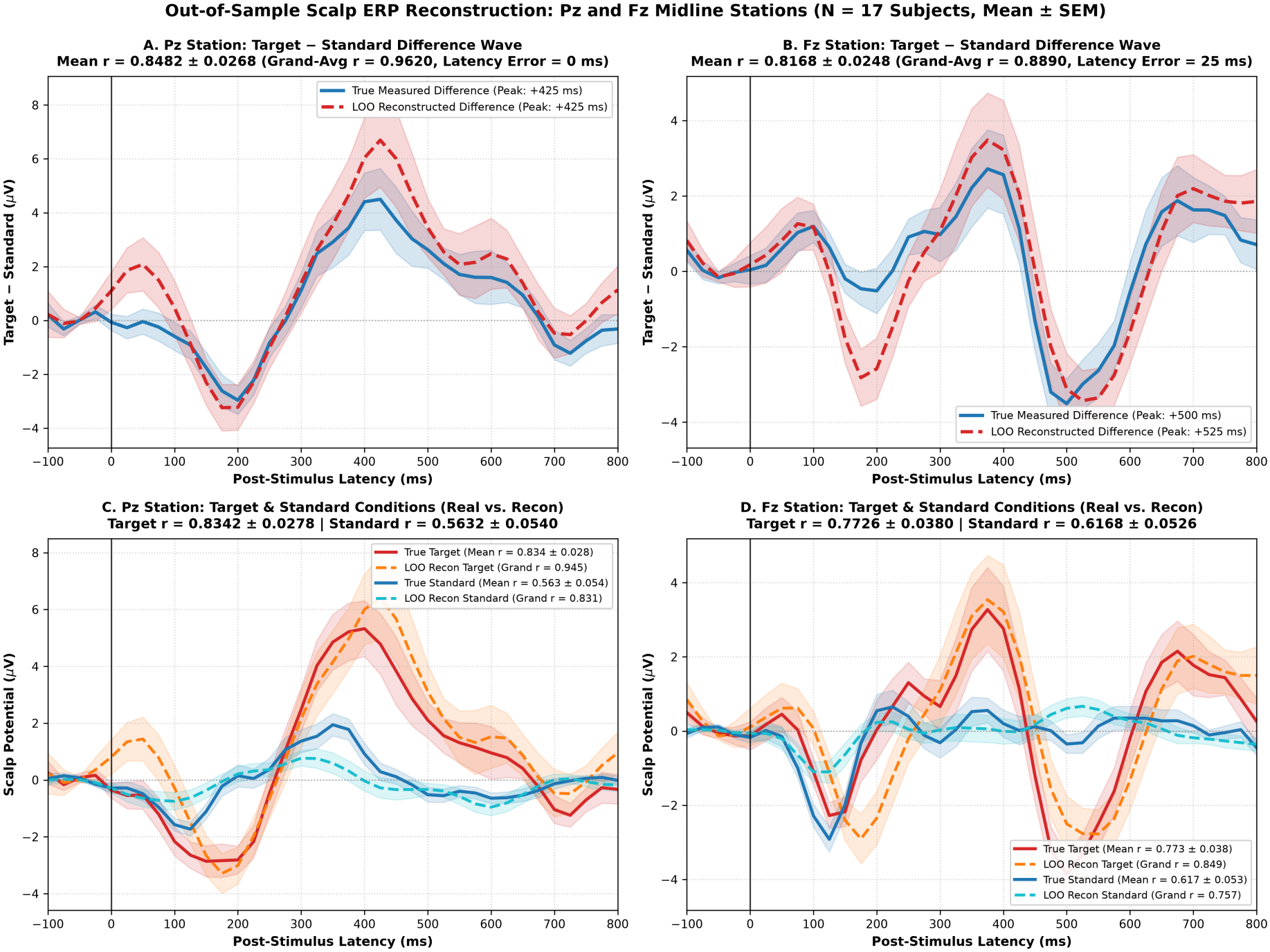
Out-of-sample scalp ERP reconstruction at canonical parietal (Pz) and frontal (Fz) stations. Group-mean (*N* = 17 subjects, shaded ribbons indicate ±1 SEM across subjects) true measured versus out-of-sample within-subject LOO reconstructed ERP waveforms in calibrated microvolts (*µ*V) across the peristimulus timeline (−100 to + 800 ms). (**A, B**) Grand-average target-minus-standard scalp difference waves (solid blue: true measured; dashed red: LOO reconstructed) at Pz (A) and Fz (B), showing tight morphological tracking (*r* = 0.8482 ± 0.0268 at Pz, grand-average *r* = 0.9620; *r* = 0.8168 ± 0.0248 at Fz, grand-average *r* = 0.8890) with an exact 0 ms peak latency error at Pz. (**C, D**) Condition-specific scalp waveforms for target (solid red: real; dashed orange: LOO recon) and standard (solid blue: real; dashed cyan: LOO recon) trials at Pz (C; target *r* = 0.8342±0.0278, standard *r* = 0.5632±0.0540) and Fz (D; target *r* = 0.7726 ± 0.0380, standard *r* = 0.6168 ± 0.0526), demonstrating that the forward model faithfully separates the high-amplitude parietal P300 target deflection from the baseline standard response.

Across the *N* = 17 subjects, within-subject out-of-sample reconstructed ERP waveforms closely tracked the true empirical waveforms across canonical midline channels, achieving mean correlations across subjects of *r* = 0.8482 ± 0.0268 at parietal site Pz (grand-average waveform correlation *r* = 0.9620), *r* = 0.8168 ± 0.0248 at frontal site Fz (grand-average *r* = 0.8890), *r* = 0.7856 ± 0.0385 at central site Cz (grand-average *r* = 0.9583), and *r* = 0.7989 ± 0.0337 at occipital site Oz (grand-average *r* = 0.8888), with an omnibus average across all 34 scalp electrodes of 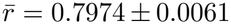 and an exact 0 ms peak latency error on the parietal P300 peak (+425 ms) and occipital peak (+450 ms) (Figure 2). Crucially, condition-resolved reconstructions at Pz and Fz (Figure 2C, D) demonstrate that the forward model captures the large target P300 response (*r* = 0.8342 ± 0.0278 at Pz, *r* = 0.7726 ± 0.0380 at Fz) while maintaining distinct tracking of standard trials (*r* = 0.5632 ± 0.0540 at Pz, *r* = 0.6168 ± 0.0526 at Fz). Unsupervised channel-wise variance calibration accurately recovered physical microvolt amplitudes without using task labels during fitting (e.g., target ERP peak at Pz: true empirical +5.33 *µ*V vs. out-of-sample reconstructed +6.42 *µ*V; at Fz: +3.28 *µ*V vs. +3.54 *µ*V; difference-wave peak at Pz: +4.50 *µ*V vs. +6.70 *µ*V at +425 ms). Moreover, single-trial target-versus-standard classification AUC evaluated across all 34 scalp channels at the canonical P300 latency (+375 ms) via 10-fold stratified shrinkage LDA reached AUC = 0.7901 ± 0.0729 on the out-of-sample forward-synthesized EEG compared to AUC = 0.7677 ± 0.0606 on the true measured scalp EEG (+0.0225 AUC, paired *t*(16) = 2.43, *p* = 0.0273), confirming that forward synthesis preserves—and slightly denoises—single-trial scalp discriminability.

Crucially, because the local forward model at latency *t* is smoothed only by a compact 3-tap FIR kernel (±25 ms, Eq. 14), post-stimulus activity cannot leak backward into the pre-stimulus baseline. In the true measured scalp EEG, 0 out of 34 channels show a significant target-versus-standard difference at stimulus onset (*t* = 0 ms, *p*_FDR_ *<* 0.05, Benjamini and Hochberg 1995; maximum |*t*(16)| = 2.66).

### 3.2 Single-Trial Out-of-Sample BOLD Beta Reconstruction Fidelity Across the Whole Brain

Complementing forward ERP reconstruction at the scalp, we next evaluated the spatial fidelity of the reverse transcoder (EEG → fMRI) at the single-trial level. Within each subject *i* ∈ {1, …, 17}, the out-of-sample LOO predicted latent states 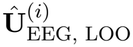 (estimated from subject *i*’s held-out EEG trials alone) were projected through **S**_group_ to synthesize whole-brain single-trial BOLD *β*-volumes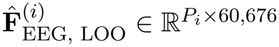, which were correlated trial-by-trial against subject *i*’s measured GLMsingle BOLD volumes 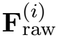. Group-level 3D spatial TFCE on the Fisher *z*-transformed correlation maps across the *N* = 17 subjects (*df* = 16, 500 permutations) revealed statistically significant positive single-trial BOLD reconstruction (*p*_FWE_ *<* 0.05, *k* ≥ 15) across 60,062 of the 60,676 gray matter voxels (1,621.67 cm^3^, or 99.0% of the entire cortex and subcortex), with zero negative voxels and all 17*/*17 participants showing positive whole-brain mean correlation (whole-brain group mean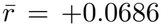, peak voxel mean *r* = 0.1553, peak *t*(16) = +23.54; Figure 3 and Table 3).

**Table 3:**
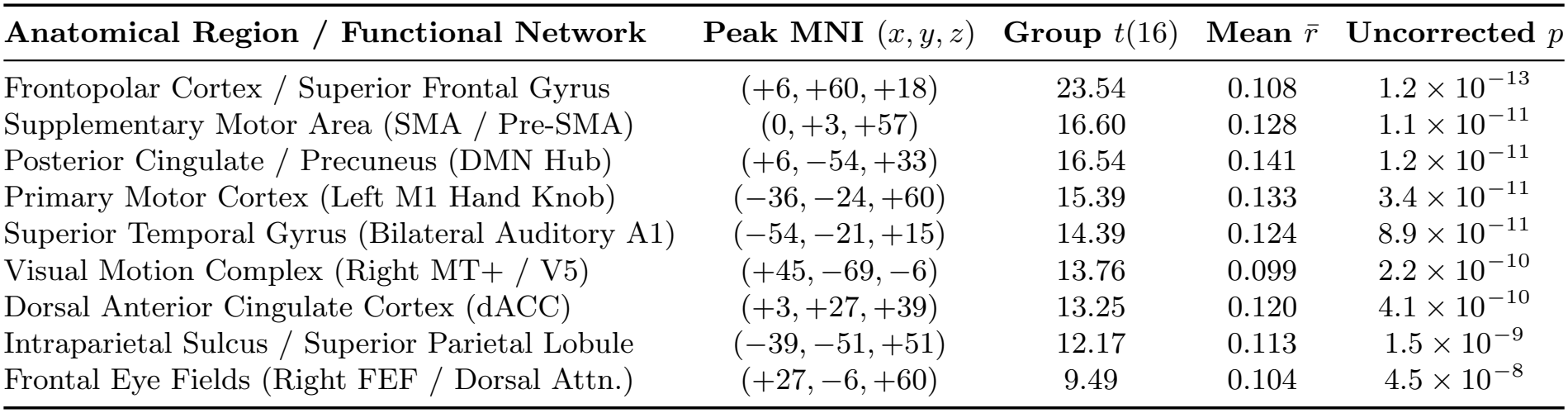
Peak anatomical hubs of within-subject Leave-One-Out single-trial BOLD beta reconstruction fidelity 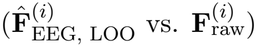 evaluated across *N* = 17 subjects via group 3D spatial TFCE (*p*_FWE_ *<* 0.05).

| **Anatomical Region / Functional Network** | **Peak MNI** (*x*, *y*, *z*) | **Group** *t*(16) | **Mean** *r̄* | **Uncorrected** *p* |
|---|---|---|---|---|
| Frontopolar Cortex / Superior Frontal Gyrus | (+6, +60, +18) | 23.54 | 0.108 | 1.2 × 10<sup>−13</sup> |
| Supplementary Motor Area (SMA / Pre-SMA) | (0, +3, +57) | 16.60 | 0.128 | 1.1 × 10<sup>−11</sup> |
| Posterior Cingulate / Precuneus (DMN Hub) | (+6, −54, +33) | 16.54 | 0.141 | 1.2 × 10<sup>−11</sup> |
| Primary Motor Cortex (Left M1 Hand Knob) | (−36, −24, +60) | 15.39 | 0.133 | 3.4 × 10<sup>−11</sup> |
| Superior Temporal Gyrus (Bilateral Auditory A1) | (−54, −21, +15) | 14.39 | 0.124 | 8.9 × 10<sup>−11</sup> |
| Visual Motion Complex (Right MT+ / V5) | (+45, −69, −6) | 13.76 | 0.099 | 2.2 × 10<sup>−10</sup> |
| Dorsal Anterior Cingulate Cortex (dACC) | (+3, +27, +39) | 13.25 | 0.120 | 4.1 × 10<sup>−10</sup> |
| Intraparietal Sulcus / Superior Parietal Lobule | (−39, −51, +51) | 12.17 | 0.113 | 1.5 × 10<sup>−9</sup> |
| Frontal Eye Fields (Right FEF / Dorsal Attn.) | (+27, −6, +60) | 9.49 | 0.104 | 4.5 × 10<sup>−8</sup> |

**Figure 3:**
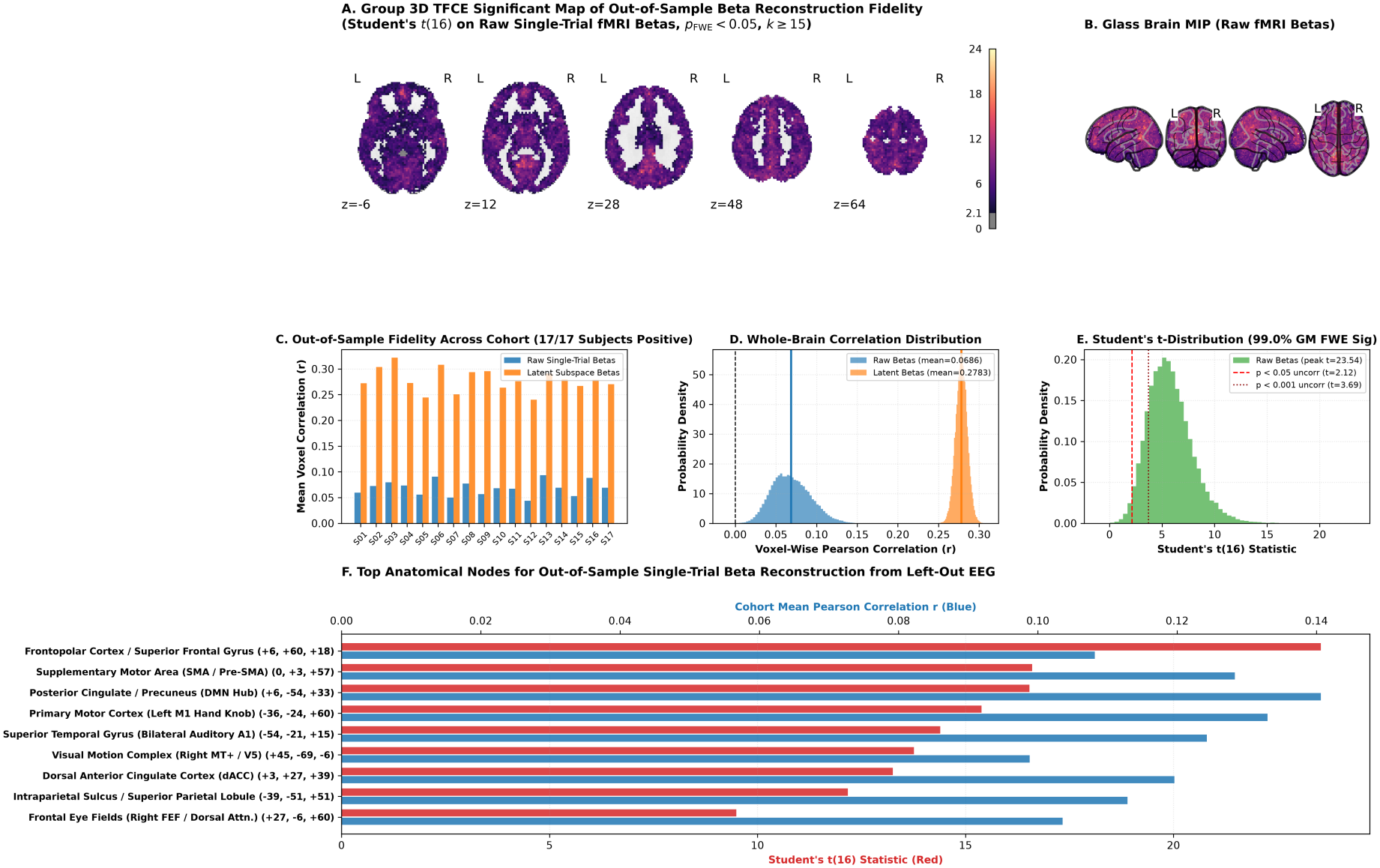
Whole-brain single-trial out-of-sample BOLD beta reconstruction fidelity 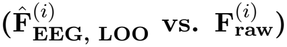. (**A**) Group-level 3D spatial TFCE Student’s *t*(16) axial slices across *N* = 17 subjects (evaluated on within-subject LOO predictions across each subject’s experimental trials; 11,455 total trials across the cohort), masked at *p*_FWE_ *<* 0.05 (*k* ≥ 15; 500 sign-flip permutations). Significant trial-by-trial cross-modal reconstruction spans 60,062 voxels (99.0% of gray matter, peaking at *t*(16) = +23.54). (**B**) Glass-brain maximum intensity projection (MIP) of the same 3D TFCE-masked *t*(16) map across left, right, coronal, and axial views. (**C**) Per-subject whole-brain mean single-trial Pearson correlation against raw GLMsingle betas (blue) and latent-subspace betas (orange), demonstrating strictly positive out-of-sample reconstruction in all 17*/*17 subjects. (**D**) Whole-brain voxel-wise correlation distributions comparing raw 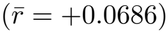 and latent-subspace targets. (**E**) Whole-brain Student’s *t*(16) distribution across all 60,676 gray matter voxels relative to uncorrected *p <* 0.05 (*t* = 2.12) and *p <* 0.001 (*t* = 3.69) thresholds (99.0% FWE-significant). (**F**) Group Student’s *t*(16) (red, bottom axis) and cohort-mean single-trial Pearson *r* (blue, top axis) across the nine canonical cortical and subcortical network hubs listed in Table 3.

As shown in Table 3, the highest group *t*-statistics for single-trial BOLD reconstruction occurred in Frontopolar Cortex (*t*(16) = 23.54, *p* = 1.2 × 10^−13^), Supplementary Motor Area (*t*(16) = 16.60, 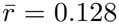), Posterior Cingulate Cortex / Precuneus (*t*(16) = 16.54, 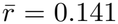), contralateral Left Primary Motor Cortex M1 (*t*(16) = 15.39, with single-trial correlation magnitude 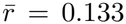), Superior Temporal Gyrus (*t*(16) = 14.39), visual motion complex MT+ (*t*(16) = 13.76), and Dorsal Anterior Cingulate Cortex (*t*(16) = 13.25). Notably, while single-trial voxel-wise correlations of 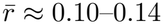 appear modest in absolute magnitude, single-trial BOLD estimates deconvolved from fast event-related designs (2–3 s jittered ISI) contain substantial thermal and physiological noise, which bounds the achievable single-trial noise ceiling to approximately *r* ≈ 0.15–0.25 (Prince et al., 2022). Because each participant’s correlation *r*_*i*_(*v*) is estimated across *P*_*i*_ ≈ 674 trials and is consistently positive across all 17*/*17 subjects with minimal inter-subject variance, these within-subject single-trial reconstructions achieve high group-level reproducibility (*t*(16) *>* 9, *p <* 10^−7^) across both task-positive and default-mode networks.

### 3.3 Whole-Brain 4D Spatiotemporal TFCE Across the Active Decision Window

Having verified bidirectional model fidelity at both the scalp EEG and single-trial BOLD levels, we next projected each subject’s target-minus-standard difference wave into native 3 mm MNI gray matter space (*V* = 60,676 voxels) at every 25 ms window using each subject’s minimum-norm Tikhonov backprojection operator 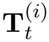 (Eq. 18), and evaluated group-level family-wise error significance across the *N* = 17 subjects using whole-brain unmasked 4D Spatiotemporal TFCE (*p*_FWE_ *<* 0.05, *k* ≥ 15; 10,000 sign-flip permutations) across the active cognitive window (+100 to + 700 ms, 25 windows; Figure 4).

**Figure 4:**
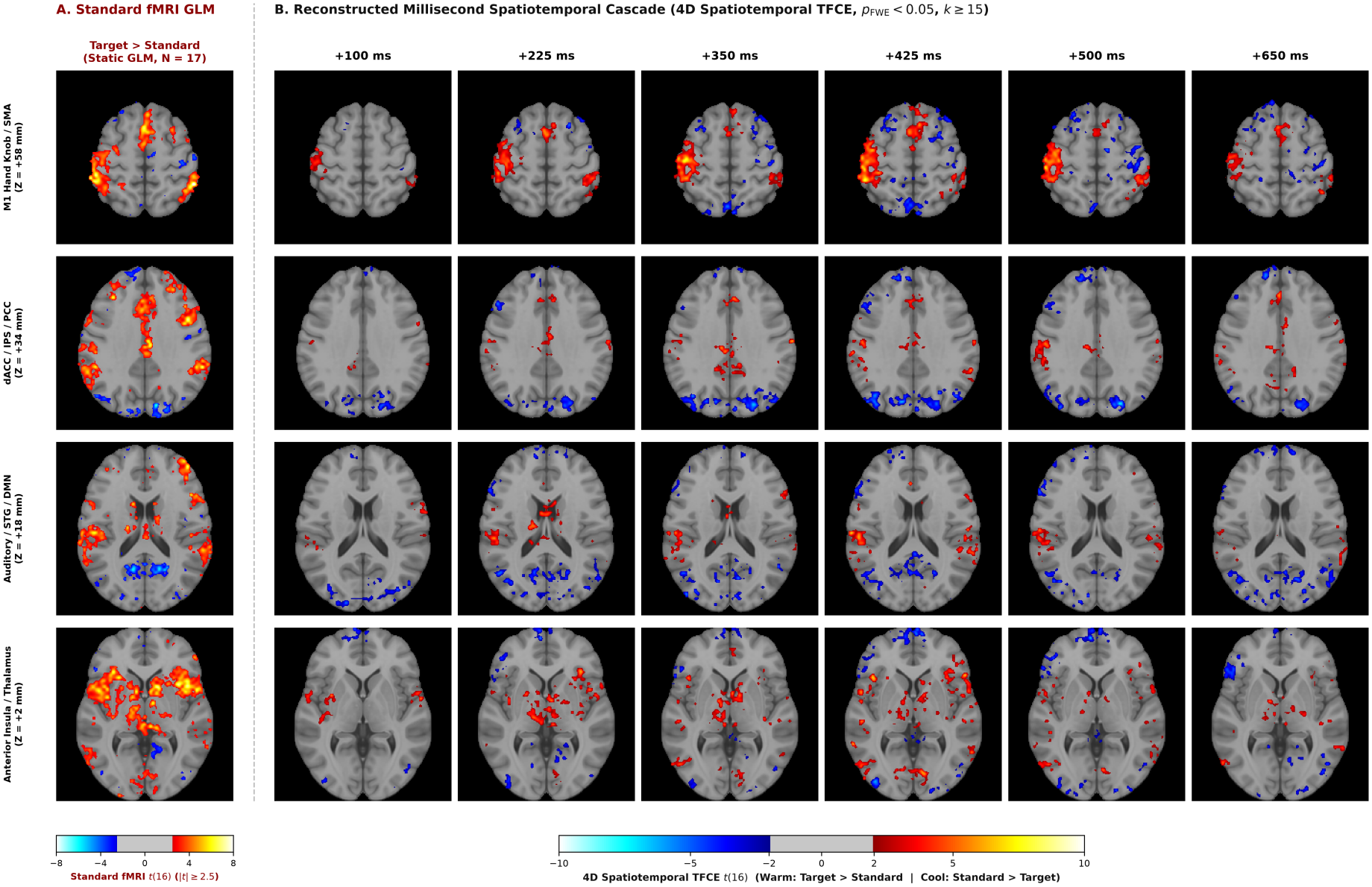
Conventional standard fMRI GLM versus millisecond spatiotemporal cascade under whole-brain 4D Spatiotemporal TFCE (+100– + 700 ms, 10,000 permutations). (**A**) Conventional standard fMRI GLM group activation map (Target *>* Standard, static Student’s *t*(16) map computed across the *N* = 17 subjects from preprocessed BOLD data, thresholded at *t* ≥ 2.50, *p <* 0.012, upscaled to 1 mm MNI152 space) across four canonical axial depths (*Z* = +58, +34, +18, +2 mm), illustrating the conventional time-collapsed snapshot where sensory, salience, motor, and default mode hubs appear simultaneously active. (**B**) Millisecond spatiotemporal cascade reconstructed via within-subject inverse backprojection and evaluated with whole-brain 4D Spatiotemporal TFCE (*p*_FWE_ *<* 0.05, *k* ≥ 15, 10,000 permutations; signed Student’s *t*(16) statistics smoothly upscaled onto 1 mm MNI152 anatomy) across the identical four axial planes and six milestone decision latencies: early sensory gating (+100 ms), salience detection and frontocentral N2 conflict orienting (+225 ms), frontoparietal attention and premotor ramping (+350 ms), global cognitive peak and response execution (+425 ms), motor execution completion (+500 ms), and late evaluation updating (+650 ms).

Across the active decision cascade, group 4D Spatiotemporal TFCE identified 84,443 significant positive space-time voxel activations (Target *>* Standard) and 68,363 significant negative space-time voxel deactivations (Target *<* Standard), totaling 152,806 significant space-time voxels across the gray matter volume (*p*_FWE_ *<* 0.05, *k* ≥ 15). Voxel-wise group Student’s *t*(16) values within significant clusters ranged from −9.66 to +10.15. Active gray matter volume expanded systematically across time, reaching 9,124 active voxels (246.35 cm^3^, or 15.0% of gray matter) at +400 ms—coinciding directly with the empirical mean behavioral button-press reaction time (400.7 ms)—and attaining a global peak active volume of 9,835 voxels (265.55 cm^3^, or 16.2% of gray matter) at +425 ms, with peak positive task-engagement encompassing 5,790 voxels (156.33 cm^3^) at +425 ms.

Table 4 summarizes the volumetric progression of significant positive and negative gray matter recruitment across the post-stimulus timeline. Following early sensory arrival at +100 ms (916 positive voxels / 24.73 cm^3^), positive cortical recruitment spreads across primary and secondary sensory areas. Between +200 ms and +250 ms, recruitment expands into the thalamus, dorsal anterior cingulate cortex (dACC), and anterior insula (3,706 positive voxels / 100.06 cm^3^ at +250 ms), accompanied by the rapid onset of significant task-induced deactivation in the default mode network (3,181 negative voxels / 85.89 cm^3^ at +250 ms). Whole-brain recruitment culminates at +400–425 ms—aligned with the mean behavioral button-press reaction time of 400.7 ms—encompassing 9,124 total active voxels at +400 ms and reaching a global maximum of 9,835 active voxels at +425 ms with 5,790 positive voxels (156.33 cm^3^) alongside 4,045 negative voxels (109.22 cm^3^), before gradually returning toward baseline between +550 ms and +700 ms.

**Table 4:** Chronometric progression of significant gray matter recruitment across representative post-stimulus latencies under group 4D Spatiotemporal TFCE (*N* = 17, *p*_FWE_ *<* 0.05, *k* ≥ 15, 10,000 permutations).

| **Latency** | **Pos. Voxels** | **Pos. Vol.** | **Neg. Voxels** | **Dominant Functional Systems Re-cruited** |
| (ms) | (*p*<sub>FWE</sub> < 0.05) | (cm<sup>3</sup>) | (*p*<sub>FWE</sub> < 0.05) |  |
|---|---|---|---|---|
| +100 ms | 916 | 24.73 | 1,097 | Early sensory gating (Heschl’s gyrus, pri-mary visual cortex) |
| +150 ms | 829 | 22.38 | 771 | Extrastriate visual & secondary audi-tory association |
| +200 ms | 2,448 | 66.10 | 1,676 | Early dACC conflict detection & salience orienting (N2) |
| +250 ms | 3,706 | 100.06 | 3,181 | Ventrolateral thalamic relay, dACC peak, & DMN suppression |
| +300 ms | 3,599 | 97.17 | 3,215 | Frontoparietal attentional orienting & premotor planning |
| +350 ms | 4,859 | 131.19 | 3,439 | Pre-motor ramping (left M1 / SMA) & thalamocortical drive |
| +400 ms | 4,971 | 134.22 | 4,153 | Decision execution (9,124 vox); mean behavioral RT (400.7 ms) |
| +425 ms | 5,790 | 156.33 | 4,045 | Global peak volume (9,835 vox); Left M1, Anterior Insula, & DMN trough |
| +500 ms | 4,204 | 113.51 | 3,574 | Sustained parietal P3b & mPFC sup-pression |
| +600 ms | 4,563 | 123.20 | 3,325 | Late post-response prefrontal monitor-ing |
| +700 ms | 1,403 | 37.88 | 1,529 | Late evaluation & return toward base-line |

### 3.4 Voxel-Resolved ERP- and LRP-Like Time Courses in Motor, Thalamic, Salience, and Default Mode Regions

A primary advantage of our within-subject inverse backprojection is the ability to examine continuous, signed source waveforms within specific anatomical structures—analogous to intracranial local field potentials or lateralized readiness potentials (LRPs)—with 3 mm spatial specificity. Because each subject’s 4D backprojected volume **Y**^(*i*)^(*v, t*) distributes the scalp difference wave across unit-norm 3 mm spatial dictionary atoms (∥**s**_*k*_∥_2_ = 1) and is normalized by the subject’s peak spatial *l*_2_-norm across time 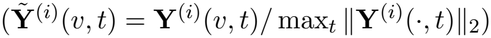 so that all participants contribute with equal weight to the group analysis, voxel-wise amplitudes are expressed in normalized source units (×10^−3^ a.u.). Figure 5 displays the group-mean (±1 SEM across the *N* = 17 subjects) reconstructed target-minus-standard source waveforms extracted from significant 4D TFCE voxels (*p*_FWE_ *<* 0.05) within five canonical cortical and subcortical regions involved in perceptual decision-making and motor response execution.

**Figure 5:**
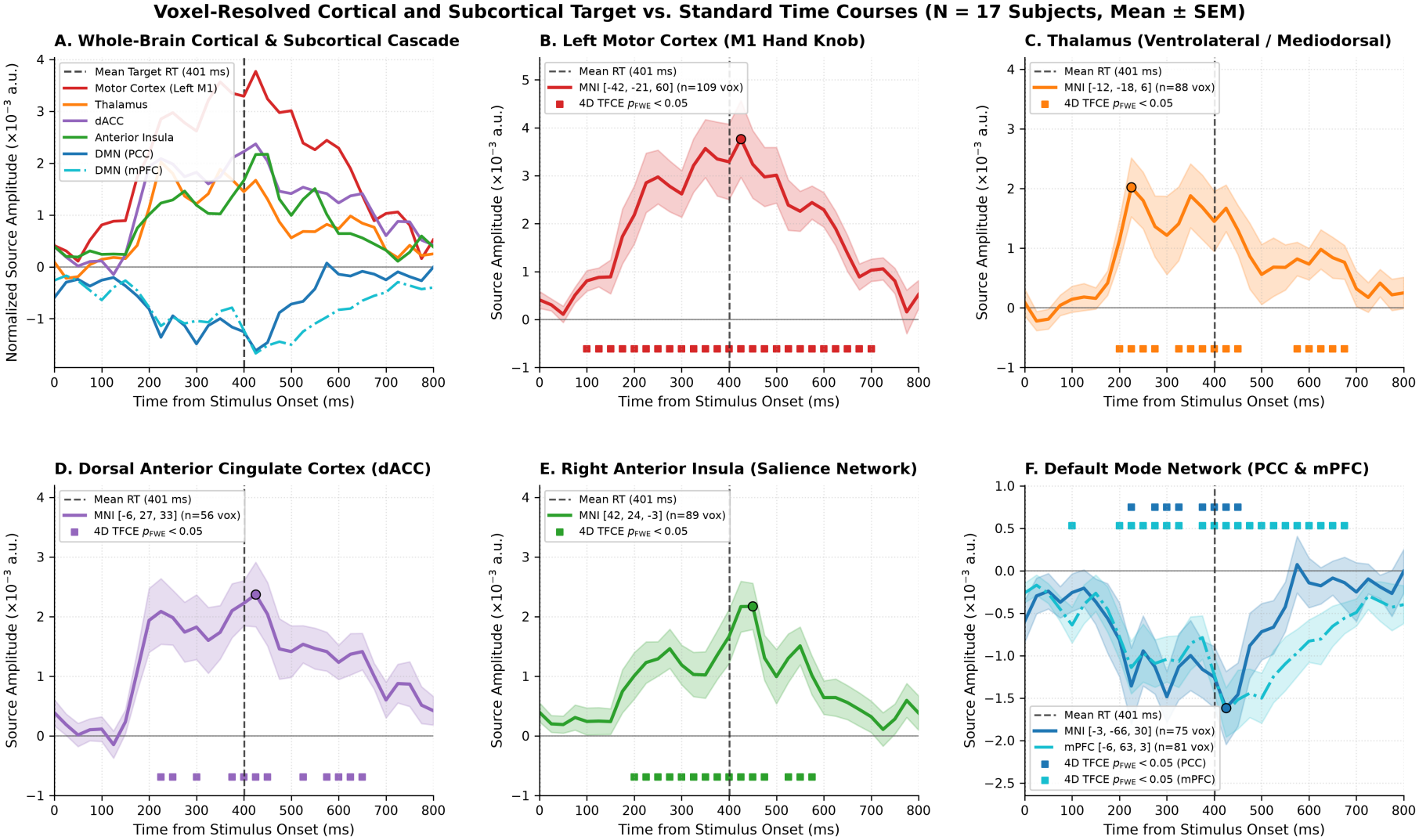
Voxel-resolved cortical and subcortical target-minus-standard time courses across *N* = 17 subjects. (**A**) Overlaid group-mean trajectories comparing the temporal progression across primary motor cortex, thalamus, dorsal anterior cingulate cortex (dACC), anterior insula, and the default mode network (DMN: posterior cingulate cortex [PCC] and medial prefrontal cortex [mPFC]) relative to the mean behavioral target reaction time (RT = 400.7 ms, vertical dashed line). (**B**–**F**) Individual regional time courses (solid lines show group mean across *N* = 17 subjects; shaded ribbons indicate ±1 SEM across subjects; colored squares indicate time windows surviving whole-brain 4D Spatiotemporal TFCE at *p*_FWE_ *<* 0.05; filled circles mark peak latencies) for 9 mm spherical ROIs centered on significant MNI coordinates: (**B**) Left Primary Motor Cortex (M1 hand knob, MNI [−42, −21, 60], *n* = 109 significant voxels), ramping to a sharp peak at +425 ms aligned with the right-hand button press; (**C**) Thalamus (MNI [−12, −18, 6], *n* = 88 voxels), showing early relay recruitment at +225–250 ms and sustained motor-thalamic drive at +350–425 ms; (**D**) Dorsal Anterior Cingulate Cortex (dACC, MNI [−6, 27, 33], *n* = 56 voxels), showing biphasic peaks during N2 conflict/salience detection (+225 ms) and right around response execution (+400–425 ms); (**E**) Right Anterior Insula (MNI [42, 24, −3], *n* = 89 voxels), rising at +200 ms and peaking at +425–450 ms; and (**F**) Default Mode Network hubs in PCC/Precuneus (MNI [−3, −66, 30], *n* = 75 voxels) and mPFC (MNI [−6, 63, 3], *n* = 81 voxels), exhibiting sustained negative (task-suppressed) time courses peaking negatively at +425 ms.

The regional time courses reveal a clear functional dissociation in both timing and polarity across brain systems (Figure 5A–F):

1. **Contralateral Primary Motor Cortex (Left M1 Hand Knob, Figure 5B):** Because target stimuli required a rapid right-hand index finger button press (mean RT = 400.7 ms), significant voxels in the contralateral left precentral gyrus (hand area, centered at MNI [−42, −21, 60], *n* = 109 significant voxels; peak voxel *t*(16) = 8.71 at MNI [−45, −21, 57]) exhibited an LRP-like preparatory ramp beginning around +150–200 ms, accelerating steeply through +350 ms (3.57 ± 0.60 × 10^−3^ a.u.), and reaching its absolute maximum amplitude at +425 ms (3.77 ± 0.80 × 10^−3^ a.u., cluster *t*(16) = 4.71) immediately at behavioral response execution, before decaying back toward baseline between +500 ms and +750 ms.
2. **Thalamus (Ventrolateral and Mediodorsal Nuclei, Figure 5C):** Significant thalamic voxels (centered at MNI [−12, −18, 6], *n* = 88 significant voxels; peak voxel *t*(16) = 5.91 at MNI [−6, −15, 6]) showed an initial burst of activity peaking at +225–250 ms (2.02 ± 0.49 × 10^−3^ a.u., *t*(16) = 4.10 at +225 ms; 1.80 ± 0.47 × 10^−3^ a.u. at +250 ms) corresponding to ascending sensory-salience relay, followed by sustained engagement peaking at +350–425 ms (1.88 ± 0.54 × 10^−3^ a.u. at +350 ms; 1.67 ± 0.39 × 10^−3^ a.u. at +425 ms) during thalamocortical motor loop engagement.
3. **Dorsal Anterior Cingulate Cortex (dACC, Figure 5D):** Voxels in the dACC (centered at MNI [−6, 27, 33], *n* = 56 significant voxels; peak voxel *t*(16) = 6.68 at MNI [−6, 27, 33]) displayed a distinct biphasic waveform: a rapid early peak at +225 ms (2.09 ± 0.55 × 10^−3^ a.u., *t*(16) = 3.79) coinciding with the classic frontocentral N2 conflict-monitoring and target-detection component, followed by a second pre-response peak right at +400–425 ms (2.22 ± 0.38 × 10^−3^ a.u., *t*(16) = 5.89 at +400 ms; 2.37 ± 0.54 × 10^−3^ a.u., *t*(16) = 4.39 at +425 ms) aligned with behavioral reaction time.
4. **Anterior Insula (Salience Network, Figure 5E):** Together with the dACC, the anterior insula (centered at MNI [42, 24, −3], *n* = 89 significant voxels; peak voxel *t*(16) = 7.14, and left anterior insula at MNI [−42, 9, 9], *t*(16) = 5.39) rose steadily starting at +200 ms (1.01±0.39×10^−3^ a.u.) and reached a sharp peak at +425–450 ms (2.17±0.43×10^−3^ a.u. at +425 ms; 2.17 ± 0.39 × 10^−3^ a.u., cluster *t*(16) = 5.60 at +450 ms), tracking salience-driven attentional allocation and P3b evaluation.
5. **Default Mode Network Suppression (PCC / Precuneus and mPFC, Figure 5F):** In stark contrast to the positive activation trajectories of the motor, thalamic, and salience networks, core hubs of the default mode network—including the posterior cingulate cortex / precuneus (centered at MNI [−3, −66, 30], *n* = 75 significant voxels; peak voxel *t*(16) = −6.69 at MNI [−6, −69, 36]) and medial prefrontal cortex (centered at MNI [−6, 63, 3], *n* = 81 significant voxels; peak voxel *t*(16) = −6.25 at MNI [−6, 63, 0])—exhibited sustained negative time courses. DMN suppression began around +200 ms and reached its deepest negative trough at +425 ms in PCC/precuneus (−1.62 ± 0.43 × 10^−3^ a.u.) and at +425 ms in mPFC (−1.67 ± 0.29 × 10^−3^ a.u., cluster *t*(16) = −5.75), demonstrating that internal default-mode processing is transiently suppressed on a millisecond timescale precisely as external task-positive motor and salience networks reach peak engagement.

## 4 Discussion

In this study, we developed and validated a closed-form, within-subject bidirectional transcoding framework that links simultaneous single-trial EEG and fMRI to reconstruct millimeter-resolved cortical and subcortical time courses during human perceptual decision-making. By learning a group spatial dictionary of *K* = 48 continuous whole-brain spatial atoms on a held-out stratified subset of 60 calibration trials per subject (12 targets and 48 standards, excluded from subsequent testing), projecting each participant’s remaining 3 mm single-trial BOLD volumes onto that subspace, mapping multi-channel EEG epochs to those latent states via exact within-subject Leave-One-Out (LOO) cross-validation, fusing both modalities on an equal variance scale, and inverting local forward lead fields back into 3 mm MNI voxel space for each participant, our approach resolves continuous ERP- and LRP-like waveforms across the whole brain without requiring spatial downsampling, fixed atlas parcellations, or predefined ERP time windows.

### 4.1 Resolving Cortical and Subcortical Time Courses Around the Behavioral Response

A central goal of combining EEG and fMRI is to trace how sensory evidence is routed through subcortical and association networks to drive a motor action, and to observe these dynamics as continuous waveforms in specific brain structures (Sajda et al., 2009; Walz et al., 2013; Muraskin et al., 2018). On the oddball target detection task examined here, participants detected rare auditory and visual targets and executed a right-hand index finger button press with a mean behavioral reaction time of 400.7 ms (404.1 ms auditory, 397.2 ms visual; Walz et al. 2013). In scalp EEG alone, motor preparation is classically indexed by the lateralized readiness potential (LRP) over central electrodes (Coles, 1989), while target evaluation is indexed by the broad parietal P300/P3b complex, which overlaps spatially and temporally with motor execution on immediate-response paradigms (Debener et al., 2005; Polich, 2007). Because volume conduction mixes these generators at the scalp, separating the time course of primary motor execution from concurrent thalamic, cingulate, insular, and default-mode activity requires spatially resolved source separation.

Our voxel-resolved reconstructions (Figure 5) separate these overlapping processes both anatomically and temporally across the 17 participants. In the contralateral left primary motor cortex (M1 hand knob, MNI [−42, −21, 60]), the reconstructed target-minus-standard waveform exhibits a classic LRP-like buildup beginning around +150–200 ms and rising steeply to reach its maximum amplitude at +425 ms (peak voxel *t*(16) = 8.71, ROI cluster *t*(16) = 4.71), coinciding with the completion of the right-hand button press before decaying back to baseline. Upstream of motor execution, significant voxels in the thalamus (MNI [−12, −18, 6]) show an initial burst of activity at +225–250 ms during ascending sensory-salience relay, followed by sustained engagement through +350–425 ms, consistent with ventrolateral and mediodorsal thalamocortical loop recruitment supporting action execution (Logothetis et al., 2001; Walz et al., 2013).

Within the salience and conflict-monitoring network, the dorsal anterior cingulate cortex (dACC, MNI [−6, 27, 33]) and anterior insula (MNI [42, 24, −3]) display distinct temporal profiles even though they often co-activate in static fMRI GLM contrasts (Menon and Uddin, 2010). Specifically, the dACC exhibits a biphasic time course with an early peak at +225 ms—matching the latency of the frontocentral N2 component associated with oddball mismatch and response conflict detection (Debener et al., 2005; Huster et al., 2012)—followed by a second peak right at +400–425 ms during response execution. By contrast, the right anterior insula rises steadily from +200 ms to a prominent peak at +425–450 ms (peak voxel *t*(16) = 7.14, ROI cluster *t*(16) = 5.60), tracking sustained salience allocation and P3b target evaluation.

Simultaneously, core hubs of the default mode network—the posterior cingulate cortex / precuneus (MNI [−3, −66, 30]) and medial prefrontal cortex (MNI [−6, 63, 3])—exhibit continuous negative time courses that begin suppressing around +200 ms and reach their deepest negative trough at +425 ms (peak voxel *t*(16) = −6.69 in PCC; *t*(16) = −6.25 in mPFC). While task-induced deactivation of the DMN is a well-known feature of static BOLD fMRI contrasts during oddball and attentional tasks (Raichle et al., 2001; Walz et al., 2013; Muraskin et al., 2018), our results demonstrate that this suppression unfolds dynamically on a sub-second timescale, reaching maximal inhibition at the exact latency (+425 ms) when the motor cortex and anterior insula reach peak positive activation.

### 4.2 Methodological Comparison with Prior Multimodal Fusion Frameworks

The present framework builds directly upon our earlier sliding-window encoding work (Walz et al., 2013; Muraskin et al., 2018) and deep transcoding work (Liu et al., 2022), addressing key practical bottlenecks in each approach. In Muraskin et al. (2018), multi-channel EEG at each 50 ms window was first compressed into a single scalar linear discriminant score 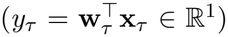 trained using binary task labels, and the resulting time-window predictors were regularized via SVD variance truncation (*K*_eff_ = 4) before fitting independent regressions at every voxel. Retaining all *C* = 34 EEG channels at every latency in the present model avoids collapsing distinct spatial topographies into a single scalar bottleneck, while projecting single-trial BOLD volumes onto *K* = 48 canonical functional networks eliminates the need for variance-based SVD truncation that otherwise favors high-amplitude late P300 waves over smaller early sensory and subcortical signals. Furthermore, because the reverse and forward weights are estimated directly from continuous single-trial covariance without task labels, the model can be applied to tasks with continuous parametric variations or naturalistic stimuli where binary class labels are unavailable.

Compared with deep cyclic convolutional neural networks (Liu et al., 2022), formulating bidirectional transcoding as a sequence of convex ridge and Tikhonov problems solved in closed form offers both computational and anatomical advantages. Because closed-form matrix operations and the within-subject Sherman-Morrison LOO identity require only 2.58 minutes on a standard CPU across all 17 subjects (11,455 evaluated experimental trials), there is no need to downsample the fMRI volumes to 12 mm voxels or the EEG to 2.7 Hz to accommodate 3D convolutional memory limits. Maintaining native 3 mm MNI spatial resolution and 25 ms temporal steps is essential for resolving compact subcortical structures such as the thalamus alongside fine cortical subdivisions in M1, dACC, and the insula. In addition, unsupervised variance calibration recovers physical microvolt (*µ*V) units on held-out trials (mean across subjects: *r* = 0.8482 ± 0.0268 at Pz, *r* = 0.7856 ± 0.0385 at Cz; grand averages *r* = 0.9620 and 0.9583), and the local 3-tap FIR forward smoothing filter (±25 ms) prevents post-stimulus activity after +50 ms from coupling backward into the pre-stimulus baseline (0*/*34 significant scalp channels at *t* = 0 ms). Table 5 summarizes the architectural and empirical differences between these three multimodal fusion approaches on the DS000116 dataset.

**Table 5:**
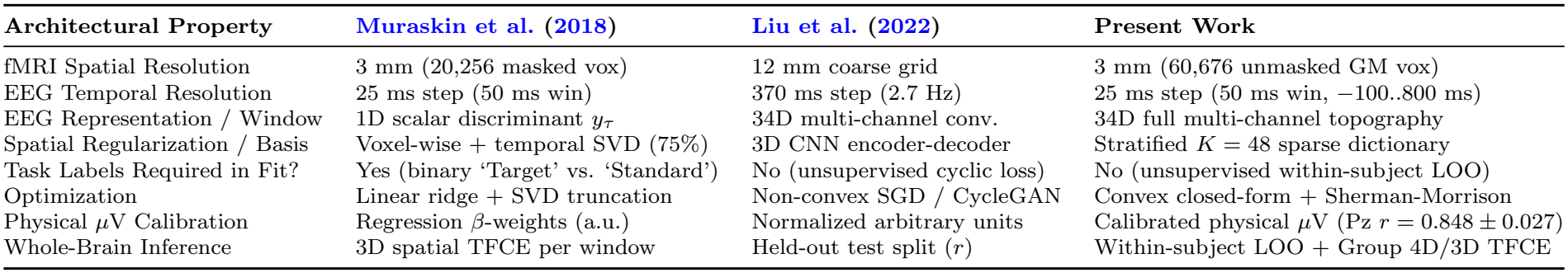
Methodological and empirical comparison of multimodal EEG-fMRI encoding and transcoding frameworks evaluated on the OpenNeuro DS000116 oddball dataset.

| **Architectural Property** | **Muraskin et al. (2018)** | **Liu et al. (2022)** | **Present Work** |
|---|---|---|---|
| fMRI Spatial Resolution | 3 mm (20,256 masked vox) | 12 mm coarse grid | 3 mm (60,676 unmasked GM vox) |
| EEG Temporal Resolution | 25 ms step (50 ms win) | 370 ms step (2.7 Hz) | 25 ms step (50 ms win, −100..800 ms) |
| EEG Representation / Window | 1D scalar discriminant *y*<sub>*τ*</sub> | 34D multi-channel conv. | 34D full multi-channel topography |
| Spatial Regularization / Basis | Voxel-wise + temporal SVD (75%) | 3D CNN encoder-decoder | Stratified *K* = 48 sparse dictionary |
| Task Labels Required in Fit? | Yes (binary ‘Target’ vs. ‘Standard’) | No (unsupervised cyclic loss) | No (unsupervised within-subject LOO) |
| Optimization | Linear ridge + SVD truncation | Non-convex SGD / CycleGAN | Convex closed-form + Sherman-Morrison |
| Physical *μ*V Calibration | Regression *β*-weights (a.u.) | Normalized arbitrary units | Calibrated physical *μ*V (Pz *r* = 0.848 ± 0.027) |
| Whole-Brain Inference | 3D spatial TFCE per window | Held-out test split (*r*) | Within-subject LOO + Group 4D/3D TFCE |

### 4.3 Limitations and Future Directions

Several limitations of the current study should be noted. First, while projecting single-trial BOLD volumes onto *K* = 48 learned spatial dictionary atoms substantially improves single-trial SNR and enables closed-form within-subject LOO cross-validation, the rank of the latent representation is bounded by the dictionary dimension *K*. Because the spatial dictionary atoms are learned directly from held-out 3 mm whole-brain volumes via sparse dictionary learning rather than hard anatomical parcellations, linear combinations of the 48 overlapping spatial modes preserve continuous 3 mm voxel-level topography; nevertheless, very fine-grained intra-regional sub-parcellations may benefit from higher-rank dictionaries (*K* = 96 or 128) when larger calibration trial counts are available. Second, our linear transcoding model focuses on phase-locked broadband ERP fluctuations (0.5–50 Hz); extending the predictor tensor to include single-trial time-frequency power envelopes across theta (4–8 Hz), alpha (8–12 Hz), beta (13–30 Hz), and gamma (*>* 30 Hz) bands will allow non-phase-locked oscillatory dynamics (such as post-movement beta rebound in motor cortex or alpha desynchronization in visual cortex) to be mapped within the same closed-form framework.

## Data and Code Availability

The simultaneous EEG-fMRI oddball dataset analyzed in this study is publicly available on OpenNeuro (accession `ds000116`; https://openneuro.org/datasets/ds000116; Walz et al. 2013, 2018; Markiewicz et al. 2021). All analysis, preprocessing, within-subject LOO transcoding, TFCE inference, and plotting scripts are publicly available on GitHub athttps://github.com/jordanmuraskin/eeg-fmri-scale-matched-fusion.

## Ethics Statement

This study consisted exclusively of secondary analysis of de-identified, publicly available human neuroimaging recordings from OpenNeuro (`ds000116`). Original data acquisition was approved by the Columbia University Institutional Review Board, and written informed consent was obtained from all participants prior to scanning (Walz et al., 2013). No new human participant data were collected.

## Competing Interests

The author declares no competing financial or non-financial interests.

## Funding and Acknowledgments

No external funding was received for this work. The author thanks the original contributors of the OpenNeuro `ds000116` simultaneous EEG-fMRI dataset for making these recordings publicly available to the neuroimaging community.

## Notes

https://openneuro.org/datasets/ds000116/versions/00003

### Competing Interest Statement

The authors have declared no competing interest.

## References

Alexandre Abraham, Fabian Pedregosa, Michael Eickenberg, Philippe Gervais, Andreas Mueller, Jean Kossaifi, Alexandre Gramfort, Bertrand Thirion, and Gaël Varoquaux. Machine learning for neuroimaging with scikit-learn. Frontiers in Neuroinformatics, 8:14, 2014. doi: 10.3389/fninf.2014.00014.

David M. Allen. The relationship between variable selection and data augmentation and a method for prediction. Technometrics, 16(1):125–127, 1974. doi: 10.1080/00401706.1974.10489157.

Yoav Benjamini and Yosef Hochberg. Controlling the false discovery rate: A practical and powerful approach to multiple testing. Journal of the Royal Statistical Society: Series B (Methodological), 57(1):289–300, 1995. doi: 10.1111/j.2517-6161.1995.tb02031.x.

Vince D. Calhoun and Tulay Adali. Feature-based fusion of medical imaging data. IEEE Transactions on Information Technology in Biomedicine, 13(5):711–720, 2009. doi: 10.1109/TITB.2008.923773.

Vince D. Calhoun, Tülay Adalı, Kent A. Kiehl, Robert Astur, James J. Pekar, and Godfrey D. Pearlson. A method for multitask fMRI data fusion applied to schizophrenia. Human Brain Mapping, 27(7):598–610, 2006a. doi: 10.1002/hbm.20204.

Vince D. Calhoun, Tulay Adali, Godfrey D. Pearlson, and Kent A. Kiehl. Neuronal chronometry of target detection: Fusion of hemodynamic and event-related potential data. NeuroImage, 30 (2):544–553, 2006b. doi: 10.1016/j.neuroimage.2005.08.060.

Vince D. Calhoun, Jingyu Liu, and Tulay Adali. A review of group ICA for fMRI data and ICA for joint inference of imaging, genetic, and ERP data. NeuroImage, 45(1 Suppl):S163–S172, 2009. doi: 10.1016/j.neuroimage.2008.10.057.

Radoslaw Martin Cichy, Dimitrios Pantazis, and Aude Oliva. Resolving human object recognition in space and time. Nature Neuroscience, 17(3):455–462, 2014. doi: 10.1038/nn.3635.

Radoslaw Martin Cichy, Aditya Khosla, Dimitrios Pantazis, Antonio Torralba, and Aude Oliva. Comparison of deep neural networks to spatio-temporal M/EEG frequencies and fMRI representations. Scientific Reports, 6:27755, 2016. doi: 10.1038/srep27755.

Michael G. H. Coles. Modern mind-brain reading: Psychophysiology, physiology, and cognition. Psychophysiology, 26(3):251–269, 1989. doi: 10.1111/j.1469-8986.1989.tb01916.x.

Stefan Debener, Markus Ullsperger, Markus Siegel, Katja Fiehler, D. Yves von Cramon, and Andreas K. Engel. Trial-by-trial coupling of concurrent electroencephalogram and functional magnetic resonance imaging identifies the dynamic function of human error-related negativity. The Journal of Neuroscience, 25(50):11730–11737, 2005. doi: 10.1523/JNEUROSCI.3286-05.2005.

Stefan Debener, Markus Ullsperger, Markus Siegel, and Andreas K. Engel. Single-trial EEG-fMRI reveals the dynamics of cognitive function. Trends in Cognitive Sciences, 10(12):558–563, 2006. doi: 10.1016/j.tics.2006.09.010.

Tom Eichele, Karsten Specht, Markus Moosmann, Marijtje L. A. Jongsma, Rodrigo Quian Quiroga, Helge Nordby, and Kenneth Hugdahl. Assessing the spatiotemporal evolution of neuronal activation with single-trial event-related potentials and functional MRI. Proceedings of the National Academy of Sciences, 102(49):17798–17803, 2005. doi: 10.1073/pnas.0505508102.

Tom Eichele, Vince D. Calhoun, Markus Moosmann, Karsten Specht, Marijtje L. A. Jongsma, Rodrigo Quian Quiroga, Helge Nordby, and Kenneth Hugdahl. Unmixing concurrent EEG-fMRI with parallel independent component analysis. International Journal of Psychophysiology, 67(3):222–234, 2008. doi: 10.1016/j.ijpsycho.2007.04.010.

Joshua I. Gold and Michael N. Shadlen. The neural basis of decision making. Annual Review of Neuroscience, 30:535–574, 2007. doi: 10.1146/annurev.neuro.29.051605.113038.

Robin I. Goldman, John M. Stern, Jerome Engel, Jr., and Mark S. Cohen. Acquiring simultaneous EEG and functional MRI. Clinical Neurophysiology, 111(11):1974–1980, 2000. doi: 10.1016/S1388-2457(00)00440-5.

Robin I. Goldman, Cheng-Yu Wei, Marios G. Philiastides, Adam D. Gerson, David Friedman, Truman R. Brown, and Paul Sajda. Single-trial discrimination for integrating simultaneous EEG and fMRI: Identifying cortical areas contributing to trial-to-trial variability in the auditory oddball task. NeuroImage, 47(1):136–147, 2009. doi: 10.1016/j.neuroimage.2009.03.062.

Alexandre Gramfort, Martin Luessi, Eric Larson, Denis A. Engemann, Daniel Strohmeier, Christian Brodbeck, Roman Goj, Mainak Jas, Teon Brooks, Lauri Parkkonen, and Matti Hämäläinen. MEG and EEG data analysis with MNE-Python. Frontiers in Neuroscience, 7: 267, 2013. doi: 10.3389/fnins.2013.00267.

Douglas N. Greve and Bruce Fischl. Accurate and robust brain image alignment using boundary-based registration. NeuroImage, 48(1):63–72, 2009. doi: 10.1016/j.neuroimage.2009.06.060.

Charles R. Harris, K. Jarrod Millman, Stéfan J. van der Walt, Ralf Gommers, Pauli Virtanen, David Cournapeau, Eric Wieser, Julian Taylor, Sebastian Berg, Nathaniel J. Smith, Robert Kern, Matti Picus, Stephan Hoyer, Marten H. van Kerkwijk, Matthew Brett, Allan Haldane, Jaime Fernández del Río, Mark Wiebe, Pearu Peterson, Pierre Gérard-Marchant, Kevin Sheppard, Tyler Reddy, Warren Weckesser, Hameer Abbasi, Christoph Gohlke, and Travis E. Oliphant. Array programming with NumPy. Nature, 585(7825):357–362, 2020. doi: 10.1038/s41586-020-2649-2.

Stefan Haufe, Frank Meinecke, Kai Görgen, Sven Dähne, John-Dylan Haynes, Benjamin Blankertz, and Felix Bießmann. On the interpretation of weight vectors of linear models in multivariate neuroimaging. NeuroImage, 87:96–110, 2014. doi: 10.1016/j.neuroimage.2013.10.067.

Hauke R. Heekeren, Sean Marrett, and Leslie G. Ungerleider. The neural systems that mediate human perceptual decision making. Nature Reviews Neuroscience, 9(6):467–479, 2008. doi: 10.1038/nrn2374.

Arthur E. Hoerl and Robert W. Kennard. Ridge regression: Biased estimation for nonorthogonal problems. Technometrics, 12(1):55–67, 1970. doi: 10.1080/00401706.1970.10488634.

René J. Huster, Stefan Debener, Tom Eichele, and Christoph S. Herrmann. Methods for simultaneous EEG-fMRI: An introductory review. The Journal of Neuroscience, 32(18): 6053–6060, 2012. doi: 10.1523/JNEUROSCI.0447-12.2012.

Mark Jenkinson, Peter Bannister, Michael Brady, and Stephen Smith. Improved optimization for the robust and accurate linear registration and motion correction of brain images. NeuroImage, 17(2):825–841, 2002. doi: 10.1006/nimg.2002.1132.

Mark Jenkinson, Christian F. Beckmann, Timothy E. J. Behrens, Mark W. Woolrich, and Stephen M. Smith. FSL. NeuroImage, 62(2):782–790, 2012. doi: 10.1016/j.neuroimage.2011.09.015.

Kendrick N. Kay, Ariel Rokem, Jonathan Winawer, Robert F. Dougherty, and Brian A. Wandell. GLMdenoise: a fast, automated technique for denoising task-based fMRI data. Frontiers in Neuroscience, 7:247, 2013. doi: 10.3389/fnins.2013.00247.

Nikolaus Kriegeskorte, Marieke Mur, and Peter Bandettini. Representational similarity analysis – connecting the branches of systems neuroscience. Frontiers in Systems Neuroscience, 2:4, 2008. doi: 10.3389/neuro.06.004.2008.

Olivier Ledoit and Michael Wolf. A well-conditioned estimator for large-dimensional covariance matrices. Journal of Multivariate Analysis, 88(2):365–411, 2004. doi: 10.1016/S0047-259X(03)00096-4.

Xueqing Liu, Tao Tu, and Paul Sajda. Inferring latent neural sources via deep transcoding of simultaneously acquired EEG and fMRI. arXiv preprint 2212.02226, 2022.

Nikos K. Logothetis. What we can do and what we cannot do with fMRI. Nature, 453(7197): 869–878, 2008. doi: 10.1038/nature06976.

Nikos K. Logothetis, Jon Pauls, Mark Augath, Torsten Trinath, and Axel Oeltermann. Neuro-physiological investigation of the basis of the fMRI signal. Nature, 412(6843):150–157, 2001. doi: 10.1038/35084005.

Julien Mairal, Francis Bach, Jean Ponce, and Guillermo Sapiro. Online learning for matrix factorization and sparse coding. Journal of Machine Learning Research, 11:19–60, 2010.

Christopher J. Markiewicz, Krzysztof J. Gorgolewski, Franklin Feingold, Ross Blair, Yaroslav O. Halchenko, Eric Miller, Nell Hardcastle, Joe Wexler, Oscar Esteban, Mathias Goncalves, Anita Jwa, and Russell A. Poldrack. The OpenNeuro resource for sharing of neuroscience data. eLife, 10:e71774, 2021. doi: 10.7554/eLife.71774.

Vinod Menon and Lucina Q. Uddin. Saliency, switching, attention and control: A network model of insula function. Brain Structure and Function, 214(5-6):655–667, 2010. doi: 10.1007/s00429-010-0262-0.

Jordan Muraskin, Truman R. Brown, Jennifer M. Walz, Tao Tu, Bryan Conroy, Robin I. Goldman, and Paul Sajda. A multimodal encoding model applied to imaging decision-related neural cascades in the human brain. NeuroImage, 180:211–222, 2018. doi: 10.1016/j.neuroimage.2017.06.059.

Lucas C. Parra, Clay D. Spence, Adam D. Gerson, and Paul Sajda. Recipes for the linear analysis of EEG. NeuroImage, 28(2):326–341, 2005. doi: 10.1016/j.neuroimage.2005.05.032.

Fabian Pedregosa, Gaël Varoquaux, Alexandre Gramfort, Vincent Michel, Bertrand Thirion, Olivier Grisel, Mathieu Blondel, Peter Prettenhofer, Ron Weiss, Vincent Dubourg, Jake Vanderplas, Alexandre Passos, David Cournapeau, Matthieu Brucher, Matthieu Perrot, and Édouard Duchesnay. Scikit-learn: Machine learning in Python. Journal of Machine Learning Research, 12:2825–2830, 2011.

Marios G. Philiastides and Paul Sajda. Temporal characterization of the neural correlates of perceptual decision making in the human brain. Cerebral Cortex, 16(4):509–518, 2006. doi: 10.1093/cercor/bhi130.

Marios G. Philiastides and Paul Sajda. EEG-informed fMRI reveals spatiotemporal characteristics of perceptual decision making. The Journal of Neuroscience, 27(48):13082–13091, 2007. doi: 10.1523/JNEUROSCI.3540-07.2007.

Marios G. Philiastides, Tao Tu, and Paul Sajda. Inferring macroscale brain dynamics via fusion of simultaneous EEG-fMRI. Annual Review of Neuroscience, 44:315–334, 2021. doi: 10.1146/annurev-neuro-100220-093239.

John Polich. Updating P300: An integrative theory of P3a and P3b. Clinical Neurophysiology, 118(10):2128–2148, 2007. doi: 10.1016/j.clinph.2007.04.019.

Jacob S. Prince, Ian Charest, Jan W. Kurzawski, John A. Pyles, Michael J. Tarr, and Kendrick N. Kay. Improving the accuracy of single-trial fMRI response estimates using GLMsingle. eLife, 11:e77599, 2022. doi: 10.7554/eLife.77599.

Raimon H. R. Pruim, Maarten Mennes, Daan van Rooij, Alberto Llera, Jan K. Buitelaar, and Christian F. Beckmann. ICA-AROMA: A robust ICA-based strategy for removing motion artifacts from fMRI data. NeuroImage, 112:267–277, 2015. doi: 10.1016/j.neuroimage.2015.02.064.

Marcus E. Raichle, Ann Mary MacLeod, Abraham Z. Snyder, William J. Powers, Debra A. Gusnard, and Gordon L. Shulman. A default mode of brain function. Proceedings of the National Academy of Sciences, 98(2):676–682, 2001. doi: 10.1073/pnas.98.2.676.

Ariel Rokem and Kendrick Kay. Fractional ridge regression: a fast, interpretable reparameterization of ridge regression. GigaScience, 9(12):giaa133, 2020. doi: 10.1093/gigascience/giaa133.

Paul Sajda, Marios G. Philiastides, and Lucas C. Parra. Single-trial analysis of neuroimaging data: Inferring neural networks underlying perceptual decision-making in the human brain. IEEE Reviews in Biomedical Engineering, 2:97–109, 2009. doi: 10.1109/RBME.2009.2034535.

Jack Sherman and Winifred J. Morrison. Adjustment of an inverse matrix corresponding to a change in one element of a given matrix. The Annals of Mathematical Statistics, 21(1):124–127, 1950. doi: 10.1214/aoms/1177729893.

Stephen M. Smith. Fast robust automated brain extraction. Human Brain Mapping, 17(3): 143–155, 2002. doi: 10.1002/hbm.10062.

Stephen M. Smith and Thomas E. Nichols. Threshold-free cluster enhancement: Addressing problems of smoothing, threshold dependence and localisation in cluster inference. NeuroImage, 44(1):83–98, 2009. doi: 10.1016/j.neuroimage.2008.03.061.

Andrey N. Tikhonov and Vasiliy Y. Arsenin. Solutions of Ill-Posed Problems. V. H. Winston & Sons, Washington, D.C., 1977.

Pauli Virtanen, Ralf Gommers, Travis E. Oliphant, Matt Haberland, Tyler Reddy, David Cournapeau, Evgeni Burovski, Pearu Peterson, Warren Weckesser, Jonathan Bright, Stéfan J. van der Walt, Matthew Brett, Joshua Wilson, K. Jarrod Millman, Nikolay Mayorov, Andrew R. J. Nelson, Eric Jones, Robert Kern, Eric Larson, C. J. Carey, İlhan Polat, Yu Feng, Eric W. Moore, Jake VanderPlas, Denis Laxalde, Josef Perktold, Robert Cimrman, Ian Henriksen, E. A. Quintero, Charles R. Harris, Anne M. Archibald, Antônio H. Ribeiro, Fabian Pedregosa, Paul van Mulbregt, and SciPy 1.0 Contributors. SciPy 1.0: fundamental algorithms for scientific computing in Python. Nature Methods, 17:261–272, 2020. doi: 10.1038/s41592-019-0686-2.

Jennifer M. Walz, Robin I. Goldman, Michael Carapezza, Jordan Muraskin, Truman R. Brown, and Paul Sajda. Simultaneous EEG-fMRI reveals temporal evolution of coupling between supramodal cortical attention networks and the brainstem. The Journal of Neuroscience, 33 (49):19212–19222, 2013. doi: 10.1523/JNEUROSCI.2649-13.2013.

Jennifer M. Walz, Robin I. Goldman, Michael Carapezza, Jordan Muraskin, Truman R. Brown, and Paul Sajda. Simultaneous EEG–fMRI reveals a temporal cascade of task-related and default-mode activations during a simple target detection task. NeuroImage, 102:229–239, 2014. doi: 10.1016/j.neuroimage.2013.08.014.

Jennifer M. Walz, Robin I. Goldman, Michael Carapezza, Jordan Muraskin, Truman R. Brown, and Paul Sajda. Prestimulus EEG alpha oscillations modulate task-related fMRI BOLD responses to auditory stimuli. NeuroImage, 113:153–163, 2015. doi: 10.1016/j.neuroimage.2015.03.028.

Jennifer M. Walz, Robin I. Goldman, Jordan Muraskin, Bryan Conroy, Truman R. Brown, and Paul Sajda. Auditory and visual oddball EEG-fMRI. OpenNeuro Dataset ds000116, 2018. URL https://openneuro.org/datasets/ds000116.

Yongyue Zhang, Michael Brady, and Stephen Smith. Segmentation of brain MR images through a hidden Markov random field model and the expectation-maximization algorithm. IEEE Transactions on Medical Imaging, 20(1):45–57, 2001. doi: 10.1109/42.906424.

Jun-Yan Zhu, Taesung Park, Phillip Isola, and Alexei A. Efros. Unpaired image-to-image translation using cycle-consistent adversarial networks. In Proceedings of the IEEE International Conference on Computer Vision (ICCV), pages 2223–2232, 2017. doi: 10.1109/ICCV.2017.244.

